# Impaired light-induced proteostasis underlies photoreceptor protein trafficking defects in BBS6-deficient human retinal organoids

**DOI:** 10.64898/2026.12.23.776468

**Authors:** Francisco Molina Gambin, Eman Elrefaay, Eva Hrubá, Anna Marie Pavlínková, Michaela Bosáková, Tomáš Bárta

## Abstract

Bardet–Biedl syndrome (BBS) is an inherited ciliopathy characterised by progressive retinal degeneration. *MKKS* (*BBS6*) encodes a chaperonin-like protein required for BBSome assembly, yet the mechanisms linking its deficiency to human retinal degeneration remain poorly understood. Here, we generated three independent CRISPR/Cas9-mediated *BBS6* knockout (KO) human induced pluripotent stem cell clones and differentiated them, alongside their isogenic parental control, into retinal pigment epithelium (iRPE) and retinal organoids. *BBS6-KO* iRPE cells exhibited transcriptional alterations in cilia-, phagocytosis- and Wnt signalling-associated genes, shortened primary cilia and impaired phagocytic capacity. Retinal specification and photoreceptor differentiation were preserved in *BBS6* KO organoids, although both rod and cone photoreceptors exhibited shorter outer segment-like structures. Light-stimulation revealed additional abnormalities in photoreceptor homeostasis. Whereas control photoreceptors redistributed rod (SAG) and cone (ARR3) arrestins towards the outer segment compartment upon light exposure, BBS6 deficiency attenuated the rod response and reversed the cone response. Furthermore, light stimulation induced a coordinated transcriptional response involving components of all three canonical unfolded protein response (UPR) branches in control organoids, whereas this response was largely attenuated in *BBS6* KO organoids. Treatment with the chemical chaperone tauroursodeoxycholic acid partially restored light-dependent cone arrestin redistribution. Together, our findings demonstrate that loss of *BBS6* compromises photoreceptor adaptation to light despite preserved retinal differentiation and identify impaired proteostatic adaptation as a potential contributor to BBS-associated retinal degeneration.

## INTRODUCTION

Inherited retinal diseases are a genetically heterogeneous group of rare neurodegenerative eye disorders characterized by progressive vision loss, affecting approximately one in 2,000 individuals worldwide (1). The loss of vision is primarily caused by the progressive degeneration of photoreceptors, highly specialized neurons that rely on precise and efficient transport of proteins through the connecting cilium from the inner to the outer segment (2). Disruption of this ciliary transport impairs photoreceptor homeostasis and leads to retinal degeneration (3).

Bardet Biedl Syndrome (BBS) is an autosomal recessive multisystemic disorder, with over 20 BBS genes identified to date (4). It has an estimated prevalence of 1:150,000 individuals in Europe and North America, presenting higher prevalence in isolated populations (4). BBS is recognized as the most common non-lethal ciliopathy diagnosed during early childhood (5). It is clinically manifested by early onset retinal degeneration typically associated with obesity, diabetes, polydactyly or kidney malformations (4).

The *MKKS* gene (also known as *BBS6*) encodes a chaperonin-like protein that, together with the related proteins BBS10 and BBS12, forms a complex with CCT/TRiC family chaperonins (6). This chaperonin-like complex is required for the correct folding and assembly of the BBSome, an octameric complex that mediates trafficking of membrane proteins to and from the cilium (7). *MKKS* mutations account for approximately 3–6% of all BBS cases and are associated with relatively severe, although clinically heterogeneous, retinal manifestations, including rod–cone and cone–rod dystrophy (8,9). Beyond its role in ciliogenesis, *MKKS* has been identified as a centrosomal protein involved in centrosome organisation and cytokinesis, suggesting additional roles in cellular homeostasis (10). Mutations in this gene are also associated with McKusick-Kaufman syndrome, characterised by postaxial polydactyly, congenital heart disease and hydrometrocolpos in females.(11,12).

Several animal models with loss of *Mkks* function have been generated. *Mkks*-null mice recapitulate the major features of BBS, including retinal degeneration through photoreceptor apoptosis, obesity, elevated blood pressure and failure of sperm flagella formation (13). Longitudinal electroretinography and optical coherence tomography revealed that *Mkks-knockout* (KO) mice show a comparatively slow retinal degeneration, with rod and cone function declining at a similar rate (14). Whether a similar pattern of photoreceptor degeneration occurs in human patients carrying *Mkks* mutations remains unclear, although clinical observations indicate considerable variability in the relative involvement of rod and cone photoreceptors (8). *Mkks* genetically interacts with other ciliopathy genes, as combining *Mkks* and *Cep290* mutant alleles in mice unexpectedly improved ciliogenesis and sensory function (15). In zebrafish, *mkks/bbs6* has been studied mainly by transient morpholino knockdown, which causes defects in Kupffer’s vesicle and convergent extension and has been used to assess the pathogenicity of human *MKKS* variants (16–18).

Despite advances in understanding the genetic basis of BBS in animal models, studying BBS-associated retinal degeneration in humans remains challenging. Limitations include the lack of relevant human retinal tissue, the inability to study the human retina on a cellular and molecular level, the lack of patient-specific drug testing platforms, and the limitations of animal models reproducing human pathophysiology (19,20). Addressing these challenges is key for making progress towards our comprehension of BBS-related retinal degeneration and developing effective treatments for this condition.

Here we generated an isogenic human model of BBS6 deficiency by introducing CRISPR/Cas9-mediated loss-of-function mutations into the *MKKS* locus of human induced pluripotent stem cells (hiPSCs), and differentiated knockout clones and their isogenic parental line into retinal pigment epithelium (iRPE) and retinal organoids. *BBS6* KO iRPE showed transcriptional dysregulation of ciliary, phagocytic and Wnt-related genes, together with reduced ciliogenesis and impaired phagocytic activity. Retinal organoids differentiated normally and expressed the expected photoreceptor markers, but developed shortened outer segment (OS)-like protrusions. Because photoreceptor OS are built and renewed under the biosynthetic load imposed by light, we examined organoids (at differentiation day 180) after light-stimulation. In control organoids, light triggered the redistribution of rod and cone arrestins towards the OS-like compartment, together with a coordinated upregulation of genes associated with the unfolded protein response (UPR). Both responses were altered in *BBS6* KO organoids. Notably, treatment with the chemical chaperone tauroursodeoxycholic acid (TUDCA) partially restored light-dependent cone arrestin redistribution. These findings suggest that impaired proteostatic adaptation to light may contribute to photoreceptor dysfunction in BBS6-associated retinal disease and highlight the potential of pharmacological approaches aimed at supporting photoreceptor homeostasis.

## RESULTS

### Generation of *MKKS* (*BBS6*) KO hiPSC lines

Despite the severe retinal phenotype observed in patients with BBS, the molecular and cellular mechanisms by which loss of *BBS6* contributes to retinal dysfunction remain poorly understood. To establish a human model of *BBS6*-associated retinal disease, we generated *MKKS* (hereafter referred to as *BBS6* KO hiPSC lines using CRISPR/Cas9-mediated genome editing. Compared with patient-derived hiPSC models, this approach provides an isogenic control, thereby minimising the influence of genetic background on the observed phenotypes. Given that a substantial proportion of pathogenic *BBS6* variants are nonsense or frameshift mutations predicted to result in loss of protein function (6), we aimed to generate complete gene KOs. This strategy allowed us to investigate the consequences of *BBS6* loss independently of mutation-specific effects.

A guide RNA targeting exon 3 of the *BBS6* locus was introduced into the parental hiPSC line (hereafter referred to as ISO-CTRL), resulting in three independent KO clones carrying distinct mutations that are predicted to disrupt the coding sequence (**Fig. 1A**). All *BBS6* KO clones maintained a typical hiPSC colony morphology indistinguishable from ISO-CTRL cells, with no apparent alterations in colony size, shape, or growth characteristics (**Fig. 1B, Fig. S1A**). To evaluate the impact of genome editing on *BBS6* expression, transcript levels were assessed using two independent RT-qPCR assays targeting different regions of the gene. Primers spanning the CRISPR-targeted region in exon 3 revealed an almost complete loss of amplification in all KO clones, confirming disruption of the edited locus (**Fig. 1C**). In contrast, a second primer pair targeting exons 4–5 detected residual transcript expression downstream of the mutation site, although expression levels were reduced compared with ISO-CTRL cells (**Fig. 1C**). These findings suggest that mutant transcripts are still generated, but are partially degraded, likely by nonsense-mediated mRNA decay. To assess the specificity of CRISPR/Cas9 editing, the top four highest-ranking predicted off-target sites were identified using the IDT CRISPR design tool (Integrated DNA Technologies, https://www.idtdna.com) and analysed by Sanger sequencing. No sequence alterations were detected at any examined locus, indicating the absence of detectable off-target mutagenesis in the generated KO clones (**Fig. S1B**). Western blot analysis of BBS6 was not included because the available antibodies (Proteintech: 13078-1-AP, Invitrogen: PA5-60653, and SantaCruz: sc-390077) did not provide sufficiently reliable and specific detection in our cellular models. Therefore, protein-level validation could not be established.

**Figure 1:**
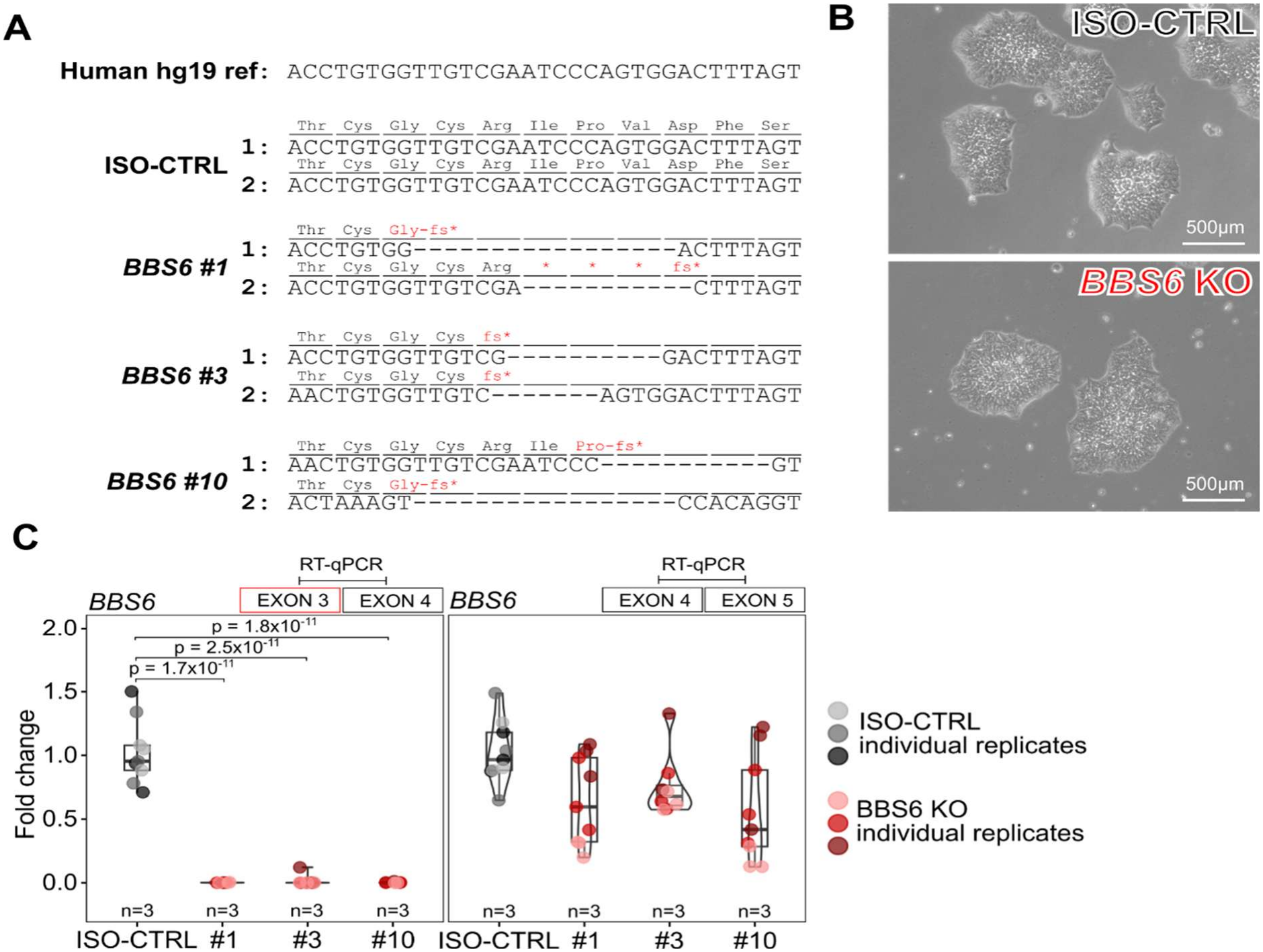
Generation of BBS6 KO hiPSC lines. **(A)** Genomic alterations induced by CRISPR/Cas9 in BBS6 (MKKS) locus identified in individual knockout (KO) clones. Predicted protein consequences of the mutations are shown above each allele. **(B)** Representative bright-field images of undifferentiated ISO-CTRL and BBS6 KO hiPSC colonies. Scale bars: 500 μm. **(C)** Quantitative PCR (qPCR) analysis of BBS6 transcript levels in ISO-CTRL and BBS6 KO hiPSC lines. Two independent primer pairs were used to assess transcript expression. Primers spanning the CRISPR/Cas9-targeted region in exon 3 (left) showed a near-complete loss of amplification in all knockout clones relative to ISO-CTRL cells. A second primer pair targeting exons 4–5 (right) detected residual transcript expression downstream of the edited region, indicating the presence of partially degraded mutant transcripts. Data are presented as fold change relative to ISO-CTRL. Statistical significance was assessed using one-way ANOVA, left graph: (F(3,8) = 1485.3, p = 1.3 × 10^−11^) followed by Tukey HSD post-hoc test, right graph: not significant.

We next examined whether *BBS6* loss affected maintenance of pluripotency in *BBS6* KO hiPSCs. Expression analysis of the pluripotency-associated genes *OCT4, SOX2*, and *NANOG* revealed comparable levels in ISO-CTRL and all *BBS6* KO hiPSC clones, indicating that disruption of *BBS6* does not impair the expression of pluripotency markers (**Fig. S1C**). To determine whether differentiation capacity was preserved, ISO-CTRL and *BBS6* KO hiPSCs were subjected to embryoid body (EB) formation assay. Quantitative PCR analysis demonstrated robust induction of lineage-specific markers representing all three germ layers, including the ectodermal marker *PAX6*, the mesodermal marker *MSX1*, and the endodermal marker *GATA6*, in EBs compared with undifferentiated hiPSCs (**Fig. S1D**). No consistent differences were observed between ISO-CTRL and *BBS6* KO lines, demonstrating that loss of *BBS6* does not compromise spontaneous trilineage differentiation potential.

### *BBS6* deficiency impairs ciliogenesis and phagocytic function in hiPSC-derived retinal pigment epithelium

Having confirmed that *BBS6* KO hiPSCs express pluripotency markers and maintain differentiation capacity, we next differentiated the cells into iRPE, a tissue whose function is critically dependent on primary cilia and which plays an essential role in supporting photoreceptor homeostasis. To investigate the consequences of *BBS6* loss, ISO-CTRL and *BBS6* KO hiPSC lines were differentiated into iRPE cells using an established differentiation protocol (**Fig. 2A**) (21). Following differentiation, both control and KO cultures developed the characteristic pigmented and cobblestone-like morphology typical for RPE cells (**Fig. 2B**), indicating that loss of *BBS6* does not prevent RPE specification.

**Figure 2.**
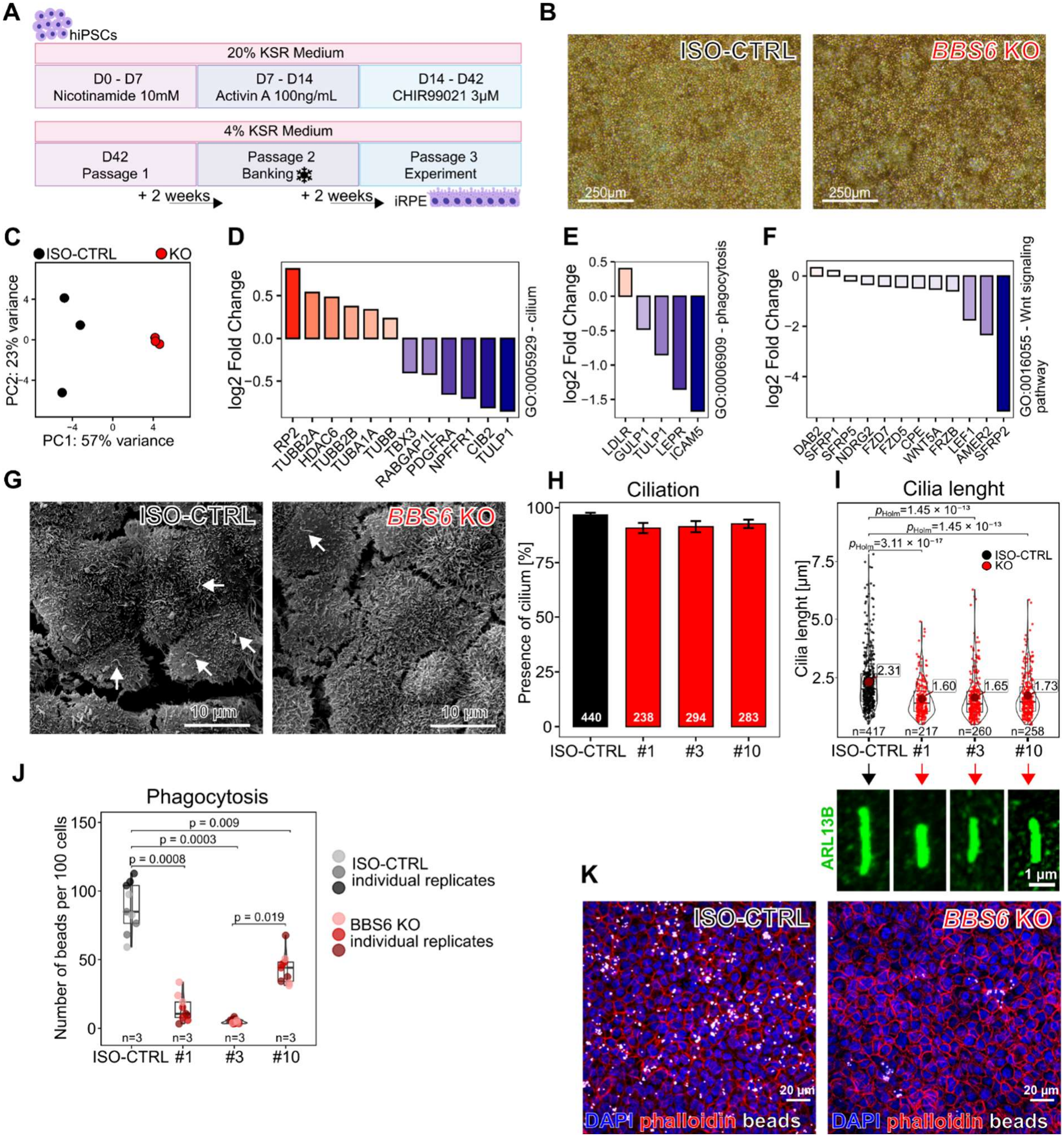
BBS6 deficiency impairs ciliogenesis and phagocytic function in hiPSC-derived retinal pigment epithelium (iRPE). (**A**) Schematic overview of the differentiation protocol used to generate iRPE cells from hiPSCs. (**B**) Representative bright-field images of ISO-CTRL and BBS6 knockout (KO) iRPE cells showing characteristic pigmentation. Scale bars: 250 μm. (**C**) Principal component analysis (PCA) of RNA-sequencing data obtained from ISO-CTRL and BBS6 KO (clone #1) iRPE cells. (**D–F**) Waterfall plots showing significantly differentially expressed genes (adjusted p < 0.05) associated with selected Gene Ontology (GO) categories identified by RNA-sequencing analysis. Genes are ranked according to their log2 fold change values. (**D**) Genes associated with cilium-related processes (GO:0005929). (**E**) Genes associated with phagocytosis (GO:0006909). (**F**) Genes associated with Wnt signaling pathway regulation (GO:0016055). Positive values indicate upregulation and negative values indicate downregulation in BBS6 KO (clone #1) iRPE cells relative to ISO-CTRL cells. (**G**) Representative scanning electron microscopy (SEM) images of ISO-CTRL and BBS6 KO iRPE cells. White arrows indicate primary cilia. Scale bars: 10 μm. (**H**) Quantification of the percentage of ciliated cells in ISO-CTRL and individual BBS6 KO clones. (**I**) Quantification of primary cilium length in ISO-CTRL and individual BBS6 KO clones based on ARL13B immunostaining. Each dot represents a single cilium. Numbers indicate mean cilium length. Representative maximum-intensity projections of ARL13B-positive primary cilia are shown below the graph. Scale bars: 1 μm. Statistical significance was assessed using Welch’s one-way ANOVA (F(3, Welch) = 31.32, p = 7.78 × 10^−19^) followed by Games–Howell post hoc multiple-comparison tests. P values shown in the figure are Holm-adjusted for multiple comparisons. (**J**) Quantification of phagocytic activity measured as the number of fluorescent beads per 100 cells in ISO-CTRL and BBS6 KO iRPE cultures. Statistical significance was assessed using one-way ANOVA (F(3,8) = 29.7, p = 8.9 × 10^−5^) followed by Tukey HSD post-hoc test. (**K**) Representative fluorescence images of the phagocytosis assay showing nuclei (DAPI, blue), F-actin (phalloidin, red), and fluorescent beads (white). Scale bars: 20 μm.

To gain insight into the molecular consequences of BBS6 deficiency, we performed RNA sequencing of ISO-CTRL and BBS6 KO iRPE cells. As this analysis was intended as a hypothesis-generating screen to identify affected pathways, it was restricted to a single KO clone (#1), which displayed the most pronounced ciliary and phagocytic phenotype (**Fig. 2I, J**).

To gain insight into the molecular consequences of *BBS6* deficiency, we performed RNA sequencing of ISO-CTRL and *BBS6* KO iRPE cells. Principal component analysis (PCA) demonstrated a clear separation between control and KO samples, indicating genotype-dependent transcriptional differences (**Fig. 2C**). Differential expression analysis identified numerous significantly dysregulated genes (**Fig. S2A**), and subsequent Gene Ontology (GO) enrichment analysis highlighted categories associated with external encapsulating structure, cell surface, and sensory organ development (**Fig. S2B, S2C**).

Given the established role of *BBS6* in ciliogenesis and BBSome assembly (6,22), we further examined differentially expressed genes associated with ciliary processes. Several cilia-related genes (GO:0005929), including *RBP1, TUBB2A, TUBA6, HTUBB2B, TUBA1A, TUBB, RAB43, PEG10, NPFFR1, CBL2*, and *TULP1*, were significantly dysregulated in *BBS6* KO iRPE cells (**Fig. 2D**). We additionally observed altered expression of genes involved in phagocytosis (GO:0006909), including *LDLR, GLUL, TULP1, EPRS*, and *ICAM5* (**Fig. 2E**). Differentially expressed Wnt pathway genes were predominantly downregulated in *BBS6* KO cells (10/12; GO:0016055; **Fig. 2F**), suggesting attenuated Wnt signalling, a pathway previously implicated in ciliary function and RPE homeostasis (20,21).

To determine whether the transcriptomic alterations in cilia-related pathways were associated with ciliary defects, we analysed primary cilia by scanning electron microscopy (SEM). Primary cilia were readily detectable on the surface of ISO-CTRL iRPE cells, whereas they appeared less frequently in *BBS6* KO cultures (**Fig. 2G**). To further assess ciliogenesis, primary cilia were visualized by ARL13B immunostaining and subsequently quantified. While the proportion of ciliated cells was only modestly reduced in *BBS6* KO lines (**Fig. 2H**), primary cilium length was significantly decreased in all three KO clones compared with ISO-CTRL cells (**Fig. 2I**), indicating impaired ciliary length regulation associated with *BBS6* deficiency. Because primary cilia regulate several essential RPE functions, including the phagocytic clearance of photoreceptor outer segments (24–26), we next asked whether the observed ciliary defects were accompanied by functional impairment. Fluorescent bead uptake assays revealed significantly reduced phagocytic activity in all *BBS6* KO clones compared with ISO-CTRL cells, with clones #1 and #3 exhibiting the most pronounced reduction (**Fig. 2J,K**). These findings demonstrate that *BBS6* deficiency does not impair iRPE differentiation and results in transcriptional alterations associated with ciliary pathways, shortened primary cilia, and impaired phagocytic function, consistent with an RPE ciliopathy phenotype and an early cellular phenotype preceding defect in retinal photoreceptors.

### *BBS6* KO organoids form shorter outer segments structures without changes in retinal cell composition

Having established that *BBS6* KO hiPSCs retain pluripotency and efficiently differentiate into iRPE cells despite exhibiting ciliary and phagocytic defects, we next asked whether *BBS6* loss affects neural retina formation and photoreceptor differentiation. ISO-CTRL and *BBS6* KO hiPSCs were differentiated into retinal organoids and analysed at early (day 30; D30) and late (day 180; D180) stage of differentiation.

At D30, organoids of both genotypes exhibited comparable spatial expression of retinal progenitor markers VSX2 and RAX and the ciliary marker ARL13B was similarly distributed along the apical surface of neuroepithelium, indicating that early retinal differentiation and apical ciliation proceed independently of *BBS6* (**Fig. 3A**). At D180, cone arrestin (ARR3) and visual arrestin (SAG) labelled cones and rods in both genotypes, with cell bodies confined to the outer nuclear layer, and rhodopsin (RHO) and peripherin-2 (PRPH2) were detected in the apical outer segment (OS)-like protrusions (**Fig. 3B**). Photoreceptor specification and the laminar organisation of the organoid were therefore preserved in the absence of *BBS6*. Although photoreceptor specification was unaffected, the OS-like protrusions of rods and cones of *BBS6* KO appeared shorter (**Fig. 3C, D, E**). The reduction was consistent across all individual KO clones.

**Figure 3.**
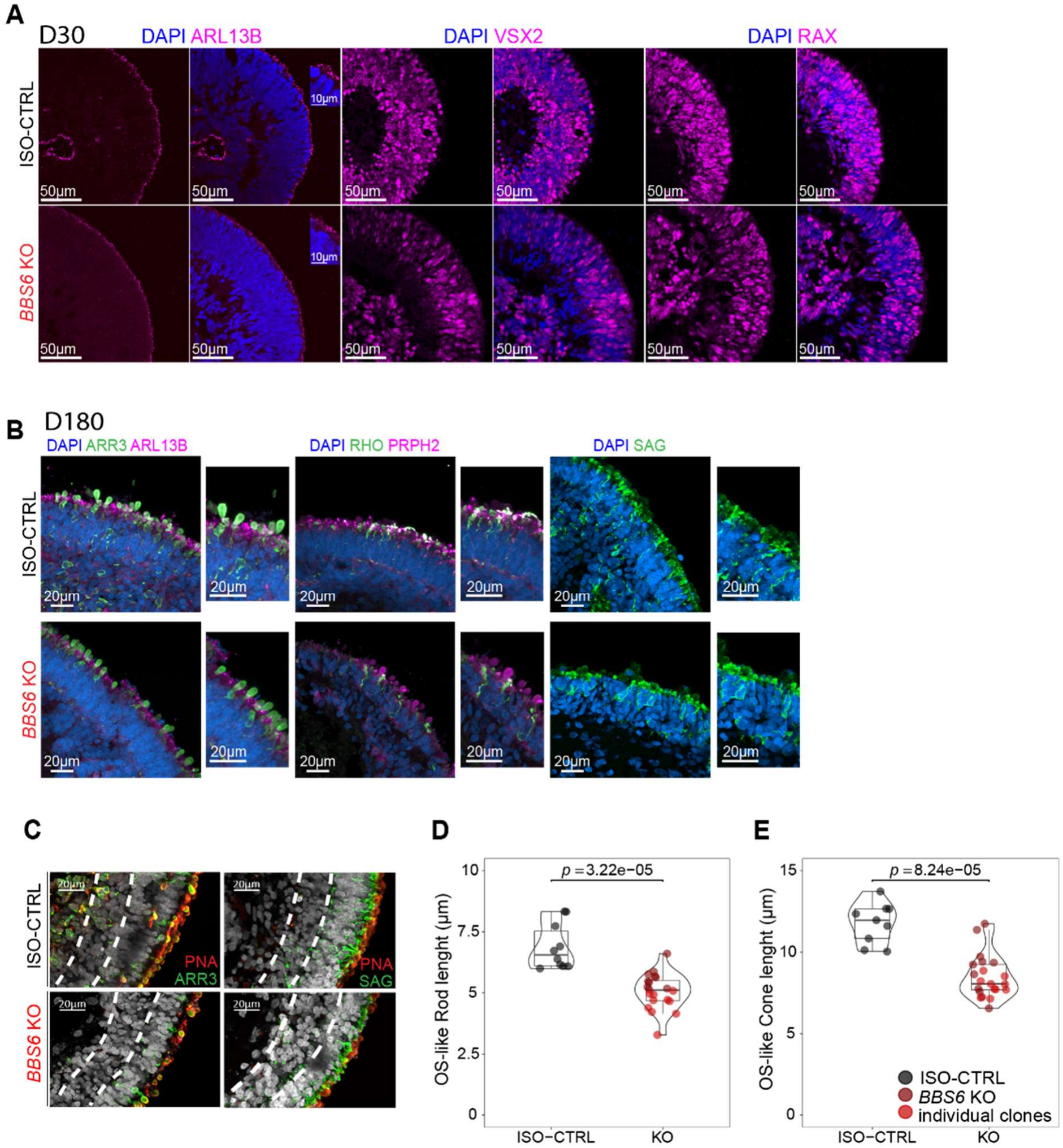
BBS6 deficiency does not impair retinal organoid differentiation. **(A)** Representative immunofluorescence images of day 30 (D30) retinal organoids derived from ISO-CTRL and BBS6 knockout (KO) hiPSCs stained for the primary cilium marker ARL13B and retinal progenitor markers VSX2 and RAX. Comparable expression patterns were observed between ISO-CTRL and BBS6 KO organoids, indicating normal early retinal specification. Scale bars: 50 μm. **(B)** Representative immunofluorescence images of day 180 (D180) retinal organoids stained for the cone photoreceptor marker ARR3 (cone arrestin), the rod photoreceptor marker RHO (rhodopsin), the photoreceptor outer segment marker PRPH2 (peripherin-2), and SAG (visual arrestin). Insets show higher magnification of the photoreceptor layer. Scale bars: 50 μm (20 μm in inlets). **(C)** Representative confocal images of D180 ISO-CTRL and BBS6 KO retinal organoids, immunolabelled for visual arrestin SAG, ARR3 and PNA to visualise OS-like protrusions. Nuclei are counterstained with DAPI. Scale bars: 20 µm. **(D, E)** Quantification of the length of rod **(D)** and cone **(C)** OS-like structures, defined by SAG and ARR3 immunolabelling respectively, in ISO-CTRL and BBS6 KO organoids.

### BBS6 deficiency disrupts light-dependent photoreceptor protein trafficking

Shortened OS-like protrusions raise the question, whether these structures are smaller or functionally compromised. BBS6 is not a BBSome subunit but is required for BBSome assembly (6,8,19) that is important for ciliary trafficking. Therefore, we hypothesized that light-stimulation would reveal functional defects not apparent during retinal differentiation that typically takes place in the dark. To test this, we exposed organoids to controlled white light using Cell LighteR, a custom illumination device that allows precise, reproducible light-stimulation of cell cultures under standard incubation conditions (27,28). We assessed the light-dependent redistribution of arrestins between the inner and outer segments, a hallmark of photoreceptor adaptation that depends on transport through the connecting cilium. Failure of arrestin to translocate has been used to demonstrate defective intraciliary transport in several ciliopathy models, including *Tulp1*-, *Lca5*- and *Tmem67*-deficient retinas, in some of which the connecting cilium appears structurally intact (29–31). For each photoreceptor, the OS-like compartment was defined as the arrestin-positive region located distal to the ARL13B signal marking the ciliary axoneme, thus providing a compartment boundary (**Fig. 4C**). The adjacent arrestin-positive region proximal to the connecting cilium encompasses both the inner segment and the cell soma; because no inner segment-specific marker was included in this analysis, these two domains could not be resolved and were therefore treated as a single proximal compartment. Fluorescence intensity was measured separately in the OS-like and proximal compartments and normalised to the respective compartment area. This arrestin distribution was expressed as the ratio of the two resulting intensity densities (OS/proximal ratio). Because both values are area-normalised, this measurement is independent of the difference in outer segment size between genotypes described above. In ISO-CTRL rods, light-stimulation increased the SAG OS/proximal ratio (**Fig. 4A**). This is consistent with light-driven translocation of rod arrestin to the OS. In BBS6 KO rods, light did not significantly increase this ratio, and SAG OS/proximal ratios remained lower than in ISO-CTRL **(Fig. 4A**). Cones showed a distinct and stronger phenotype. In ISO-CTRL cones, light-stimulation robustly increased the ARR3 OS/proximal ratio (**Fig. 4B**). In *BBS6* KO cones, this ratio was already elevated in the dark and approached the level of light-stimulated controls. Light-stimulation did not increase it further but significantly reduced it (**Fig. 5B**). Thus, loss of *BBS6* disrupts both the dark-adapted distribution of cone arrestin and its light-dependent redistribution.

**Figure 4:**
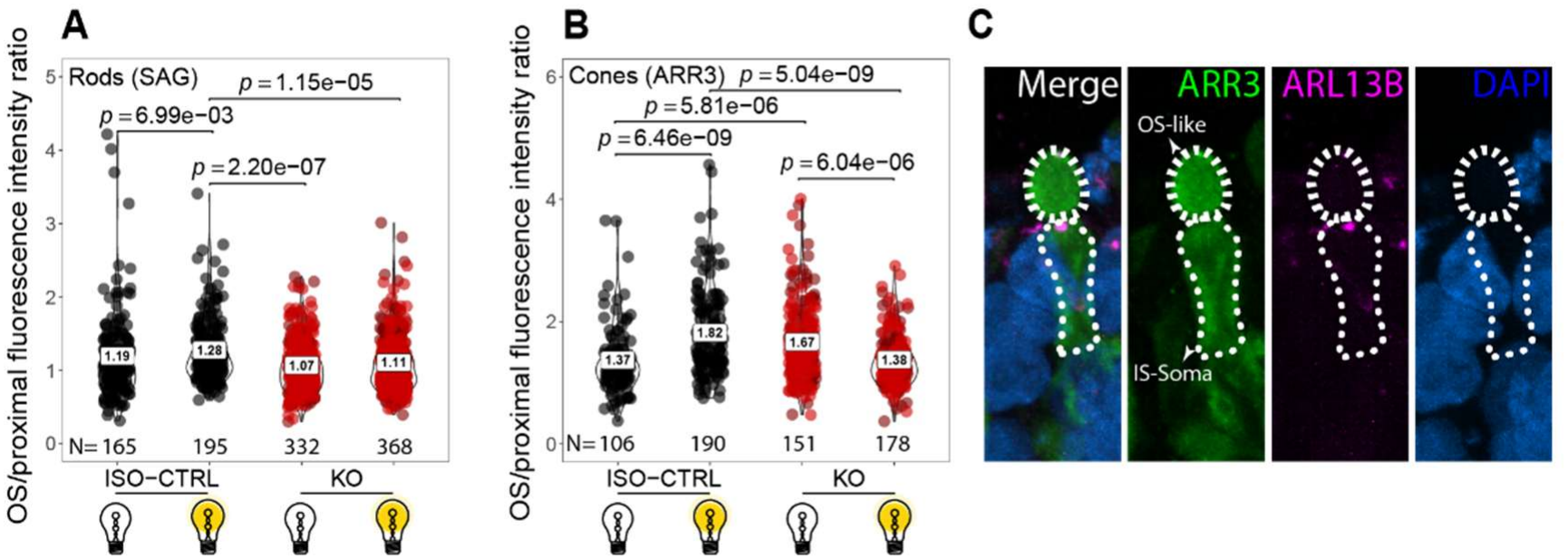
BBS6 deficiency shortens outer segment-like structures and disrupts light-dependent arrestin distribution in human photoreceptors. **(A, B)** Quantification of arrestin distribution for SAG in rods **(A)** and ARR3 in cones **(B)**. For each photoreceptor, the OS-like compartment was defined as the arrestin-positive region distal to the ARL13B signal, and the proximal compartment as the contiguous arrestin-positive region comprising the inner segment and soma. Fluorescence intensity in each compartment was normalised to the corresponding compartment area and expressed as the OS/proximal intensity ratio. Numbers within the plots indicate group medians; N indicates the number of individual photoreceptors analysed per group. **(C)** Segmentation strategy on a representative photoreceptor, showing the OS-like compartment (dashed outline) and the proximal compartment (dotted outline).

**Figure 5:**
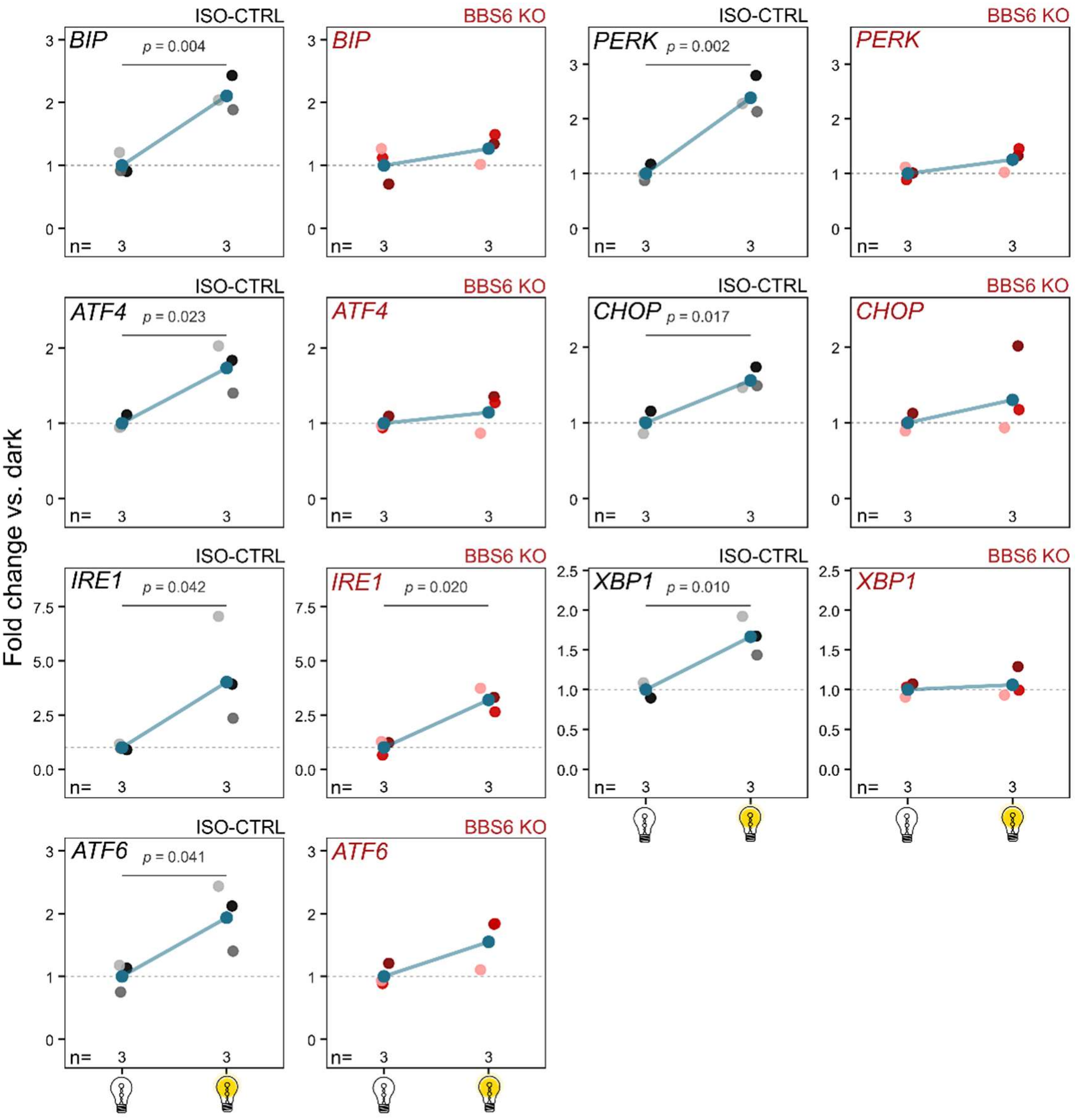
BBS6 deficiency attenuates the light-induced transcriptional response of UPR-associated genes. RT-qPCR analysis of UPR-associated transcripts in ISO-CTRL and BBS6 KO retinal organoids at day 180 of differentiation. Organoids were maintained in darkness or light-stimulated with white light (100 lx, 12 h). Analysed transcripts include ER stress marker BIP (HSPA5), components of the PERK pathway (PERK (EIF2AK3), ATF4), the IRE1 pathway (IRE1 (ERN1), XBP1), the ATF6 pathway (ATF6) and the pro-apoptotic UPR effector CHOP (DDIT3). Expression levels were normalised to GAPDH and are presented as fold change relative to dark-maintained organoids of the same genotype. Individual dots represent independent differentiations, with colour shades distinguishing individual differentiation runs. Teal dots indicate geometric means, and connecting lines illustrate changes in mean expression upon light stimulation. Dashed horizontal lines indicate a fold change of 1. Dark and light conditions were compared within each genotype using a two-tailed unpaired Welch’s t-test on log2-transformed fold-change values (n = 3 independent differentiations per condition). Only p-values < 0.05 are shown.

### BBS6 deficiency disrupts the coordinated light-induced unfolded protein response in retinal organoids

Our observation that *BBS6* KO organoids display altered light-dependent distribution of cone and rod arrestins raised the possibility that *BBS6*-KO photoreceptors are compromised in their capacity to handle the biosynthetic demand imposed by light illumination. BBS6 is a chaperonin-like protein acting with the CCT/TRiC complex during BBSome assembly (22), and its loss may therefore affect protein folding capacity independently of ciliary transport. We therefore asked whether light-stimulation engages the UPR in human retinal organoids, and whether this response is altered by loss of *BBS6*.

ISO-CTRL and *BBS6* KO retinal organoids were maintained in darkness or light-stimulated for 12 h as described above, and UPR transcripts were quantified by RT-qPCR. We assessed the ER chaperone *BIP* (*HSPA5*) as a general indicator of ER stress, together with components of the three canonical UPR branches: *PERK* (*EIF2AK3*) and its effector *ATF4, IRE1* (*ERN1*) and *XBP1*, and *ATF6*, as well as the proapoptotic effector *CHOP* (*DDIT3*). In ISO-CTRL organoids, light stimulation upregulated transcripts of all three UPR branches (**Fig. 5**). These results show that white light at physiological intensity is a proteostatic challenge for human retinal organoids. The light intensity used here (100 lx) lies within the range of intrauterine illuminance (10–100 lx) (32). We previously showed that light-stimulation in this range does not induce apoptosis, oxidative stress or overheating in retinal organoids (27,28). The UPR activation observed here therefore reflects a physiological adaptive response and not light-induced damage. To our knowledge, such a response has not been described in retinal organoids before. In contrast, *BBS6* KO organoids failed to induce a comparable response. None of *BIP, PERK, ATF4, ATF6, XBP1 or CHOP* was significantly induced by light, and IRE1 was the only transcript that retained significant light-dependent increase (**Fig. 5**).

To directly assess the effect of *BBS6* loss on the transcriptional response to light, we additionally analysed transcript levels normalised to *GAPDH* without normalisation to the respective dark conditions (**Fig. S3**). Two-way ANOVA revealed a significant main effect of light for all seven analysed genes. Importantly, significant genotype × light interactions were detected for PERK (p = 0.0057) and XBP1 (p = 0.0174), demonstrating that the light-dependent regulation of these transcripts is affected by *BBS6* loss.

These findings indicate that loss of *BBS6* alters the trafficking of phototransduction proteins and compromises the ability of photoreceptors to engage the adaptive stress machinery that normally accompanies light exposure (14). Given that OS renewal depends on sustained protein synthesis and folding, an inability to upregulate ER chaperone and UPR signalling capacity under illumination would be expected to become progressively limiting over time, providing a plausible link between defective BBSome assembly and the late-onset photoreceptor degeneration characteristic of BBS.

### TUDCA restores light-dependent cone arrestin distribution in BBS6 KO photoreceptors

Since *BBS6* KO organoids failed to upregulate UPR-associated transcripts upon light stimulation (**Fig. 5**), we asked whether *BBS6* KO photoreceptors lack the chaperone capacity required to cope with the light-induced folding demand. We therefore treated ISO-CTRL and *BBS6* KO organoids with the chemical chaperone tauroursodeoxycholic acid (TUDCA, 2 mM, 24 h) and quantified the ARR3 and SAG OS/proximal ratios in darkness and after light stimulation **(Fig. 6**). To assess the effect of TUDCA on light-dependent arrestin redistribution, we calculated a light responsiveness index by dividing the geometric mean OS/proximal ratio of light-stimulated organoids by that of dark-maintained organoids within each genotype and treatment condition. Values above 1 indicate redistribution towards the OS-like compartment, whereas values below 1 indicate a shift in the opposite direction. The distribution of OS/proximal ratios in individual photoreceptors is shown in **Fig. 6A, B, F, G** to illustrate cell-to-cell variability. For statistical analysis, ratios were averaged per organoid (**Fig. 6C, D, H, I**). In cone photoreceptors, TUDCA did not significantly alter the light response of ISO-CTRL organoids (light responsiveness index: 1.24 without TUDCA versus 1.27 with TUDCA; p = 0.744; **Fig. 6C, E**). In contrast, TUDCA reversed the abnormal light response of BBS6 KO organoids, increasing the responsiveness index from 0.88 to 1.13 (p = 0.0053; **Fig. 6D, E**). The genotype dependence of this effect was supported by a significant genotype × light × TUDCA interaction (p = 0.036). Thus, TUDCA restored the direction of light-dependent ARR3 redistribution in *BBS6* KO organoids, although the magnitude of the response remained numerically lower than in controls.

**Figure 6.**
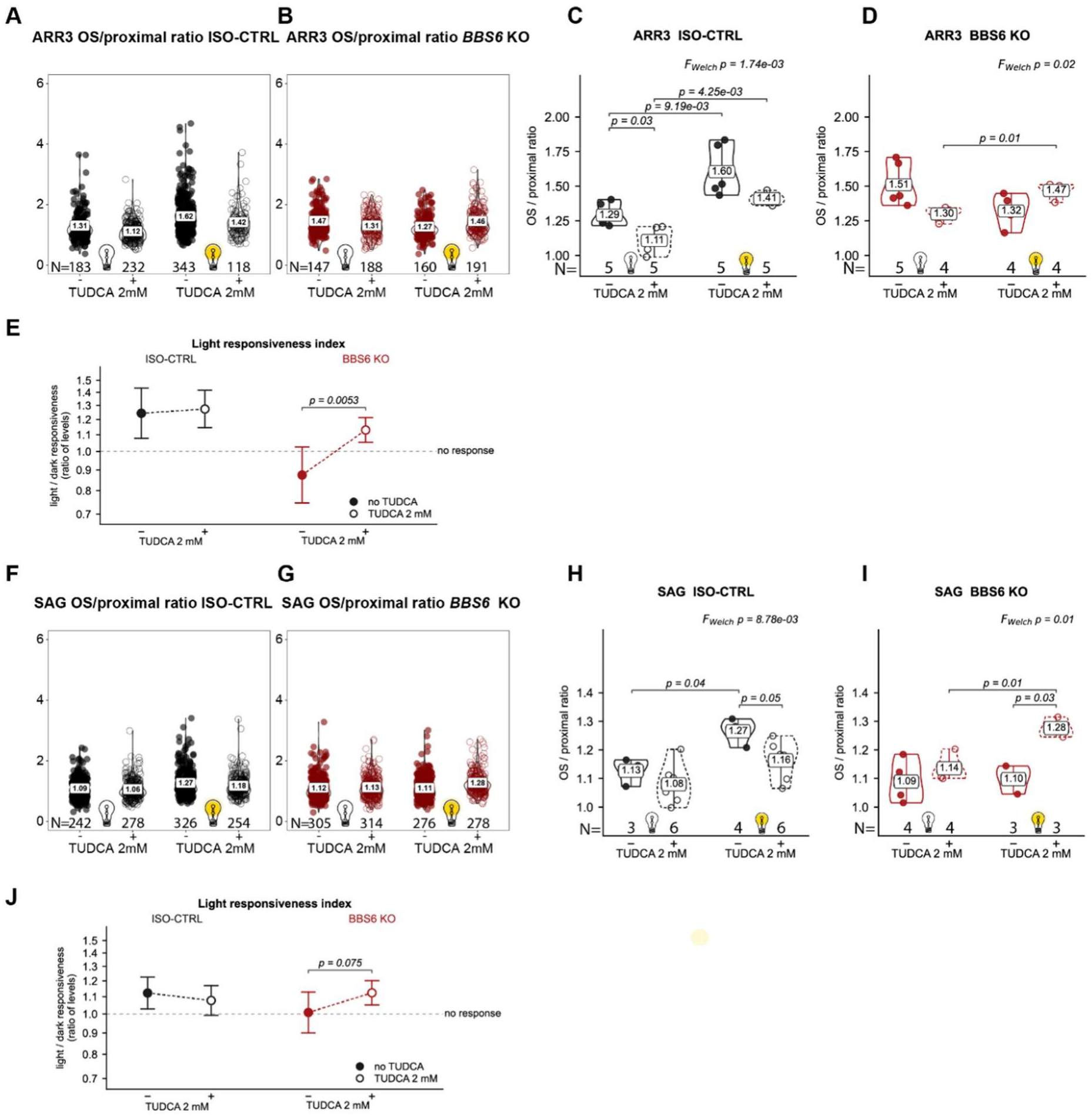
TUDCA restores light-dependent cone arrestin distribution in BBS6 KO retinal organoids. ISO-CTRL and BBS6 KO retinal organoids were cultured with or without TUDCA (2 mM, 24h) and maintained in darkness or light-stimulated with white light (100 lx, 12 h). Arrestin distribution was quantified as the ratio of fluorescence intensity in the OS-like compartment to that in the proximal compartment. **(A, B)** ARR3 OS/proximal ratios in individual cone photoreceptors of ISO-CTRL (A) and BBS6 KO (B) organoids. Each dot represents one cell; values in boxes indicate medians. **(C, D)** ARR3 OS/proximal ratios per organoid in ISO-CTRL (C) and BBS6 KO (D) organoids. Each dot represents the mean of one organoid; values in boxes indicate medians. **(E)** Cone light responsiveness index, calculated as the ratio of the geometric mean OS/proximal ratio under light to that in darkness, for each genotype and treatment. Filled circles, untreated; open circles, TUDCA-treated. Error bars indicate 95% confidence intervals. The dashed line (1.0) denotes no light response. **(F–J)** Corresponding analyses of rod arrestin (SAG): single-cell data for ISO-CTRL (F) and BBS6 KO (G), per-organoid data for ISO-CTRL (H) and BBS6 KO (I), and the rod light responsiveness index (J). In A–D and F–I, groups were compared using Welch’s one-way ANOVA followed by a post-hoc test; only p-values < 0.05 are shown. In E and J, p-values indicate the light × TUDCA interaction within each genotype, tested by two-way ANOVA on log2-transformed per-organoid ratios. Complete statistical results are provided in Table 1. Panels A, B, F and G display the distribution of individual photoreceptors and are shown for illustration; all statistical inference was performed at the organoid level (C, D, H, I; Table 1).

In rod photoreceptors, TUDCA similarly increased the light responsiveness index of *BBS6* KO organoids from 1.01 to 1.12, although this effect did not reach statistical significance (p = 0.075; **Fig. 6I, J**). No significant effect of TUDCA on the light response was observed in ISO-CTRL rods (p = 0.459; **Fig. 6H, J**). Complete statistical results are provided in **Table S1**.

These results demonstrate that pharmacological chaperone support restores the direction of light-dependent cone arrestin localisation in *BBS6* KO human photoreceptors without perturbing the corresponding response in isogenic controls. This is consistent with the trafficking defect arising from insufficient proteostatic capacity.

## DISCUSSION

In this study, we established an isogenic human stem cell model of *BBS6*-associated retinal disease combining hiPSC-derived iRPE and retinal organoids to investigate the consequences of *BBS6* loss. Although retinal differentiation was preserved, *BBS6* KO resulted in ciliary abnormalities and impaired functions of differentiated retinal cells. In iRPE cells, *BBS6* KO resulted in transcriptional alterations, shortened primary cilia, and impaired phagocytic activity. In retinal organoids, early retinal specification and photoreceptor differentiation were preserved, but both rod and cone photoreceptors developed shorter outer segment-like structures. Light-stimulation revealed additional abnormalities, including altered arrestin distribution and decreased transcriptional response of UPR-associated genes. Importantly, treatment with the chemical chaperone TUDCA partially restored light-dependent cone arrestin redistribution. Our findings suggest that *BBS6* KO compromises ciliary function and the capacity of retinal cells to adapt to the physiological demands associated with photoreceptor activity.

Previous studies using animal models of BBS have provided important insights into the role of BBS proteins in ciliary trafficking and photoreceptor degeneration (14,15,19,33). However, the cellular events linking *BBS6* to retinal dysfunction in humans remain poorly understood. The use of an isogenic hiPSC-based model allowed us to investigate the consequences of *BBS6* loss in two distinct retinal cell models while minimising the influence of genetic background. The consequences of *BBS6* loss were first apparent in iRPE cells. Despite acquiring the characteristic pigmentation and cobblestone morphology of differentiated RPE, *BBS6* KO cells exhibited distinct transcriptional changes, shortened primary cilia and reduced phagocytic capacity. The preservation of RPE differentiation despite these abnormalities is consistent with the established role of BBS6 as a chaperonin-like protein involved in BBSome assembly and, indirectly, in ciliary trafficking and signalling (6).

Interestingly, RPE thickness is preserved in *Bbs6*-KO mice, in contrast to *Bbs5-* and *Bbs8-*KO animals (14), consistent with the absence of morphological abnormalities in our iRPE cultures. Among the transcriptional changes observed, the predominant downregulation of Wnt pathway-associated genes is particularly relevant given the role of primary cilia in regulating Wnt signalling and RPE homeostasis. Although the relationship between altered ciliary signalling and impaired phagocytosis remains to be established, the latter may have important implications for photoreceptor survival. Given the continuous renewal of photoreceptor outer segments, reduced phagocytic capacity of the RPE could exacerbate intrinsic photoreceptor defects *in vivo*, thereby contributing to retinal degeneration through a non-cell-autonomous mechanism.

In retinal organoids, *BBS6* loss did not noticeably affect early retinal specification, organisation or photoreceptor differentiation. Nevertheless, the shorter OS-like structures observed in both rods and cones suggest that BBS6 contributes to the structural maturation and/or maintenance of photoreceptors. This observation is consistent with findings in *Mkks*-null mice, which develop abnormal outer segments and exhibit progressive retinal degeneration (15). Notably, substantial outer retinal thinning has been reported in *Bbs6*-KO mice, while optomotor responses remain largely preserved (14), suggesting that structural abnormalities may precede functional decline. Beyond its role in BBSome assembly, BBS6 interacts with CEP290, a component of the ciliary transition zone implicated in ciliary architecture and protein trafficking (15), and with MACF1, a cytoskeletal linker required for basal body docking and photoreceptor cilium maintenance (34). These findings suggest that *BBS6* loss primarily compromises the maintenance of specialised photoreceptor compartments, while not affecting retinal lineage specification, potentially increasing photoreceptor vulnerability as functional demands increase during maturation.

While structural abnormalities were already apparent under basal culture conditions, light-stimulation revealed a more pronounced defect in *BBS6* KO photoreceptors. Recent studies have established light as an important physiological stimulus in human retinal organoids, capable of eliciting molecular responses and promoting photoreceptor maturation (27,35). Light exposure therefore represents not only a physiological stimulus but also a means of probing cellular processes that may remain insufficiently engaged under conventional dark culture conditions. Given the continuous requirement for protein trafficking between photoreceptor compartments, light-dependent protein redistribution provides a particularly relevant readout of ciliary function. Our findings suggest that although *BBS6* KO photoreceptors retain the capacity to differentiate and establish distinct cellular compartments, their ability to dynamically regulate protein distribution in response to light is compromised.

Interestingly, the consequences of *BBS6* loss differed between rods and cones. Whereas rods exhibited an attenuated light-dependent redistribution of SAG, cones displayed both an altered distribution of ARR3 under dark conditions and a reversal of its normal response to light. The cone phenotype therefore cannot be explained simply by a reduced capacity to deliver proteins to the outer segment. Instead, it suggests a broader disruption of the mechanisms governing arrestin localisation and its regulation by light. Given that arrestin redistribution depends on the balance between diffusion, compartment-specific protein interactions and phototransduction activity, the observed phenotype may reflect alterations in protein retention or availability and not directly defect in ciliary transport alone. This raises the possibility that the consequences of *BBS6* loss extend beyond impaired BBSome-mediated trafficking and involve a more general disturbance of photoreceptor protein homeostasis.

The chaperonin-like nature of BBS6 raises the possibility that impaired protein homeostasis contributes to the abnormal light response of *BBS6* KO photoreceptors. Interestingly, light stimulation of control retinal organoids induced a coordinated transcriptional response involving components of all three canonical UPR branches, together with the ER chaperone BIP and the downstream effector CHOP. This response may represent a physiological adaptation to the increased demands on protein homeostasis associated with photoreceptor activity. In *BBS6* KO organoids, however, this transcriptional response was largely reduced with IRE1 as the only transcript that increased upon light-stimulation, suggesting a compromised capacity to adapt to light-induced cellular demands. Given the continuous synthesis, trafficking and renewal of outer segment proteins, even a modest reduction in proteostatic capacity could have cumulative consequences for photoreceptor homeostasis. Although BBS6 primarily acts in the cytosolic machinery responsible for BBSome assembly, its deficiency may indirectly affect ER homeostasis by altered protein processing and trafficking. The association between ciliary dysfunction and impaired proteostatic adaptation may therefore represent an important component of BBS-associated retinal degeneration.

Further support for a contribution of altered proteostasis to the photoreceptor phenotype comes from the partial rescue achieved with the chemical chaperone TUDCA (36–38). Notably, TUDCA restored the direction of light-dependent cone arrestin redistribution in *BBS6* KO organoids despite the underlying genetic defect. This suggests that at least part of the phenotype is pharmacologically modifiable and is not solely determined by structural ciliary abnormalities. Our findings raise the possibility that enhancing proteostatic capacity could alleviate some of the cellular consequences of *BBS6* loss. Such an approach may be relevant in the context of progressive retinal degeneration, where supporting photoreceptor homeostasis could complement strategies aimed at correcting the primary genetic defect.

Several limitations of this study should be acknowledged. Although retinal organoids recapitulate key aspects of human retinal development and photoreceptor differentiation, their outer segments remain structurally less mature than those of the native retina (27). Furthermore, the absence of RPE monolayer on photoreceptors represents a limitation to investigate the combined consequences of RPE and photoreceptor dysfunction. The present study also relies on arrestin localisation as a readout of light-dependent photoreceptor responses and not directly assessing protein trafficking dynamics or photoreceptor function. Similarly, transcriptional changes in UPR-associated genes do not necessarily reflect the activation state of individual UPR signalling pathways. Future studies addressing these mechanisms at the protein and functional levels, together with prolonged light exposure, will be important to establish whether impaired proteostatic adaptation contributes directly to progressive photoreceptor degeneration.

In conclusion, our findings suggest that BBS6 is largely dispensable for human retinal differentiation but is important for maintaining the specialised structure and function of differentiated retinal cells. The emergence of a more pronounced phenotype upon light-stimulation highlights the importance of photoreceptor activity in revealing the cellular consequences of ciliary dysfunction. Moreover, the altered transcriptional response of UPR-associated genes and the partial rescue achieved with TUDCA point towards impaired proteostatic adaptation as a potential contributor to BBS-associated retinal degeneration. Importantly, our study highlights the importance of incorporating physiological stimuli into human stem cell-based disease models to uncover pathogenic mechanisms that may remain masked under conventional culture conditions.

## METHODS

### Human induced pluripotent stem (hiPS) cells culture and knockout generation

hiPSCs (M8 cell line,(39–41)) were cultured on vitronectin-coated culture dishes in Essential 8 medium (Gibco) supplemented with 1× Antibiotic-Antimycotic (Gibco). Cells were maintained at 37 °C in a humidified incubator with 5% CO_2_ and passaged every 4–5 days, depending on colony size and confluency, using 0.5 mM EDTA.

### CRISPR/Cas9-mediated BBS6 knockout generation and characterisation

For transfection, the culture medium was replaced with 1 mL of mTeSR supplemented with ZellShield 1 approximately 1–3 h prior to transfection, when hiPSC cultures had reached ~60% confluency with small, evenly distributed colonies. A transfection mixture consisting of 2.5 μg of plasmid DNA containing the CRISPR/Cas9 construct targeting BBS6, 125 μL Opti-MEM, 8 μL Lipofectamine™ Stem (Thermo Fisher Scientific), and an additional 125 μL Opti-MEM was prepared according to the manufacturer’s instructions. The mixture was incubated for 10–15 min at room temperature and subsequently added to the hiPSC cultures. Cells were incubated overnight, after which the medium was replaced with Essential 8 medium. Cells were then subjected to single-cell sorting, and individual clones were expanded and split into two wells of a 24-well plate: one well was used for continued culture, while the second was used for genotyping. Genomic DNA was extracted using a rapid alkaline lysis protocol. Briefly, cells were washed with PBS, lysed in 100 mM NaOH, incubated at 95 °C for 20 min, and neutralized with 40 mM Tris-HCl. The lysates were incubated at 4 °C for at least 1 h, and 1.5–2 μL was used as template for PCR amplification of the genomic region encompassing the CRISPR/Cas9 target site. PCR products were submitted to the institutional core facility for Sanger sequencing to determine the genotype of individual clones.

### CRISPR OFF target screening

To assess potential off-target effects of CRISPR/Cas9 genome editing, the four highest-ranking predicted off-target sites were identified using the IDT CRISPR Design Tool (Integrated DNA Technologies, https://www.idtdna.com). hiPSCs were cultured and harvested for genomic DNA (gDNA) extraction. Genomic DNA corresponding to off-target sites 1, 3 and 4 was obtained using an alkaline lysis method based on NaOH, followed by neutralization with Tris buffer. For off-target site 2, genomic DNA was isolated using the Blood & Cell Culture DNA Mini Kit (QIAGEN), according to the manufacturer’s instructions. Purified DNA samples were subsequently submitted for Sanger sequencing to assess potential off-target modifications at the selected genomic loci.

### EB formation assay

EBs were generated by harvesting hiPSCs and seeding them into poly-HEMA (poly(2-hydroxyethyl methacrylate); Sigma-Aldrich)-coated U-bottom 96-well plates at a density of 5,000 cells per well in Essential 8 medium supplemented with 20 μM Y-27632. After 48 h, the medium was replaced with DMEM supplemented with 10% fetal bovine serum (FBS), 1% GlutaMAX, 1% non-essential amino acids (all Thermo Fisher Scientific), 1× ZellShield™, and 100 μM β-mercaptoethanol (Sigma-Aldrich). EBs were cultured for 15 days before being harvested.

### RPE differentiation

RPE cells were differentiated according to a previously published protocol (21). hiPSCs were seeded onto laminin-coated (Sigma-Aldrich) 12-well plates and cultured until they reached approximately 80% confluency. Differentiation was initiated using high-glucose DMEM (Gibco) supplemented with 1× Minimum Essential Medium Non-Essential Amino Acids (Gibco), 1× GlutaMAX (Gibco), 1× Antibiotic-Antimycotic (Gibco), 50 μM β-mercaptoethanol (Sigma-Aldrich), and 20% KnockOut Serum Replacement (Gibco) from day 0 to day 42. Following the first passage, the concentration of KnockOut Serum Replacement was reduced to 4%. To promote RPE differentiation, 10 mM nicotinamide was added from day 0 to day 7, 100 ng/mL Activin A from day 7 to day 14, and 3 μM CHIR99021 from day 14 to day 42. The differentiation medium was replaced every 2–3 days. On day 42, cells were dissociated by incubation with TrypLE Express Reagent (Gibco) for 30–40 min and replated at a 1:1 ratio onto laminin-coated 6-well plates. Mature hiPSC-derived RPE cells were cryopreserved at passage 1 or 2 using Synth-a-Freeze (Gibco).

### Phagocytosis assay

The phagocytic activity of RPE cells was assessed using fluorescent microspheres as a surrogate for photoreceptor outer segments, as previously described with minor modifications (42,43). RPE cells were seeded onto laminin-coated glass coverslips in 24-well plates and cultured for 24 h prior to the assay. Red fluorescent 1.0 μm polystyrene microspheres (FluoSpheres™, Thermo Fisher Scientific) were coated with vitronectin (5 μg/mL) in 20 mM HEPES binding buffer for 1 h at 37 °C, blocked with 0.1% bovine serum albumin (BSA) in HEPES binding buffer for 1 h at 37 °C, washed, and resuspended in HEPES binding buffer to a final concentration of 1.5 × 10^9^ beads/mL. RPE cultures were incubated with the vitronectin-coated microspheres for 24 h at 37 °C in the dark to allow receptor-mediated phagocytosis. Following incubation, excess microspheres were removed by washing the cells five times with PBS. Cells were fixed with 4% paraformaldehyde for 10 min, permeabilized with 0.2% Triton X-100 for 5 min, and stained with CoraLite® Plus 488 Phalloidin (1:400) for 45 min to visualize F-actin, followed by DAPI staining for 5 min to label nuclei. Coverslips were mounted using Fluoroshield™ mounting medium (Sigma-Aldrich) and imaged by confocal fluorescence microscopy. Three randomly selected fields were imaged from each of three technical replicates for every biological replicate, with three independent biological replicates analyzed per experimental group. The number of internalized microspheres and DAPI-positive nuclei was manually quantified using Fiji/ImageJ. Phagocytic activity was expressed as the number of internalized microspheres per 100 cells to normalize for differences in cell density between images.

### Retinal organoid differentiation

Retinal organoids were generated according to previously established protocols (44,45)with minor modifications. hiPSCs maintained in Essential 8 medium (Gibco) were seeded into poly(2-hydroxyethyl methacrylate) (poly-HEMA)-coated U-bottom 96-well plates (Greiner) at a density of 5,000 cells per well. After 48 h (designated day 0 of differentiation), the medium was replaced with neural induction medium (NIM) consisting of DMEM/F12 (1:1) supplemented with 1% N2 supplement (Thermo Fisher Scientific), 1× GlutaMAX, 1× MEM non-essential amino acids (NEAA), and 1× Antibiotic-Antimycotic (Gibco). On day 6, recombinant human BMP4 (PeproTech, Cranbury, NJ, USA) was added to the culture medium at a final concentration of 1.5 nM. Half of the medium was replaced with fresh NIM every other day. On day 8, spheroids were transferred to non-adherent Petri dishes and maintained in suspension culture. On day 16, the medium was changed to retinal differentiation medium (RDM), consisting of DMEM/F12 (1:1) supplemented with 2% B27 supplement without vitamin A, 1× MEM non-essential amino acids (NEAA), 1× GlutaMAX, and 1× Antibiotic-Antimycotic. Half of the medium was replaced every other day. During this stage, retinal spheroids were periodically selected based on their morphology, and non-retinal tissue was removed by microdissection when necessary. From day 42 onward, organoids were maintained in three-dimensional retinal differentiation medium (3D-RDM) consisting of DMEM High Glucose/F12 (3:1) supplemented with 2% B27 supplement without vitamin A, 1× MEM non-essential amino acids (NEAA), 1× GlutaMAX, 1× Antibiotic-Antimycotic, 5% fetal bovine serum (FBS), 100 μM taurine, and 1× chemically defined lipid concentrate. Fresh all-trans retinoic acid (0.5 μM) was added at each medium change until day 100, after which organoids were maintained in the same medium without retinoic acid. Medium was replaced every other day throughout the differentiation period. To prevent organoid fusion and attachment during long-term culture, organoids were periodically separated by gentle microdissection using spring scissors.

### Light-stimulation of retinal organoids

Retinal organoids between day 150 and day 180 of differentiation were used for light-stimulation experiments unless otherwise indicated. One day prior to stimulation, individual organoids were transferred into clear, round-bottom, ultra-low attachment 96-well plates containing fresh phenol red-free culture medium, with one organoid per well. Light-timulation was performed using the Cell LighteR illumination system as previously described (27,28). Briefly, the LED module was placed inside a standard tissue culture incubator, and the 96-well plate was positioned directly above the illumination source. A black lid was used to minimize ambient light exposure. Light-stimulation was initiated the following day using white light at an intensity of 100 lux for 12 hours, unless indicated otherwise. During stimulation, organoids were maintained under standard culture conditions.

### TUDCA treatment

Prior to light stimulation, retinal organoids were treated with 2 mM tauroursodeoxycholic acid (TUDCA) (#T0266, Merck) for 24 h by supplementing the culture medium with TUDCA. Following treatment, TUDCA was maintained in the culture medium throughout the subsequent light-stimulation period, as described above.

### RNA extraction and RT-qPCR

Total RNA was extracted from human induced pluripotent stem cells (hiPSCs), RPE cells, and retinal organoids using RNA Blue Reagent (Top-Bio, Vestec, Czech Republic) followed by purification with the Direct-zol™ RNA MicroPrep Kit (ZYMO Research, Irvine, CA, USA), according to the manufacturer’s instructions. Samples were washed twice with PBS and lysed in RNA Blue Reagent. Retinal organoid samples consisted of pooled material from approximately 4–5 organoids per biological replicate. Lysates were homogenized using an insulin syringe and either processed immediately or stored at −80°C until RNA extraction. RNA concentration was determined, and 500–1000 ng of total RNA was used for reverse transcription whenever sufficient material was available. Complementary DNA (cDNA) synthesis was performed using the High-Capacity cDNA Reverse Transcription Kit (Applied Biosystems™, Thermo Fisher Scientific). Quantitative real-time PCR was performed using SYBR Green I master mix (Top-Bio) on a LightCycler® 480 Real-Time PCR System (Roche Diagnostics GmbH, Mannheim, Germany). Primer sequences are provided in (**Table 2**) Gene expression levels were normalized to the endogenous reference gene GAPDH, and relative expression changes were calculated using the comparative threshold cycle method (ΔΔCt). RT-qPCR analyses were performed using three independent biological replicates per condition. Comparisons were performed within each experimental model independently (hiPSCs, RPE cells, or retinal organoids).

**Table 1:**
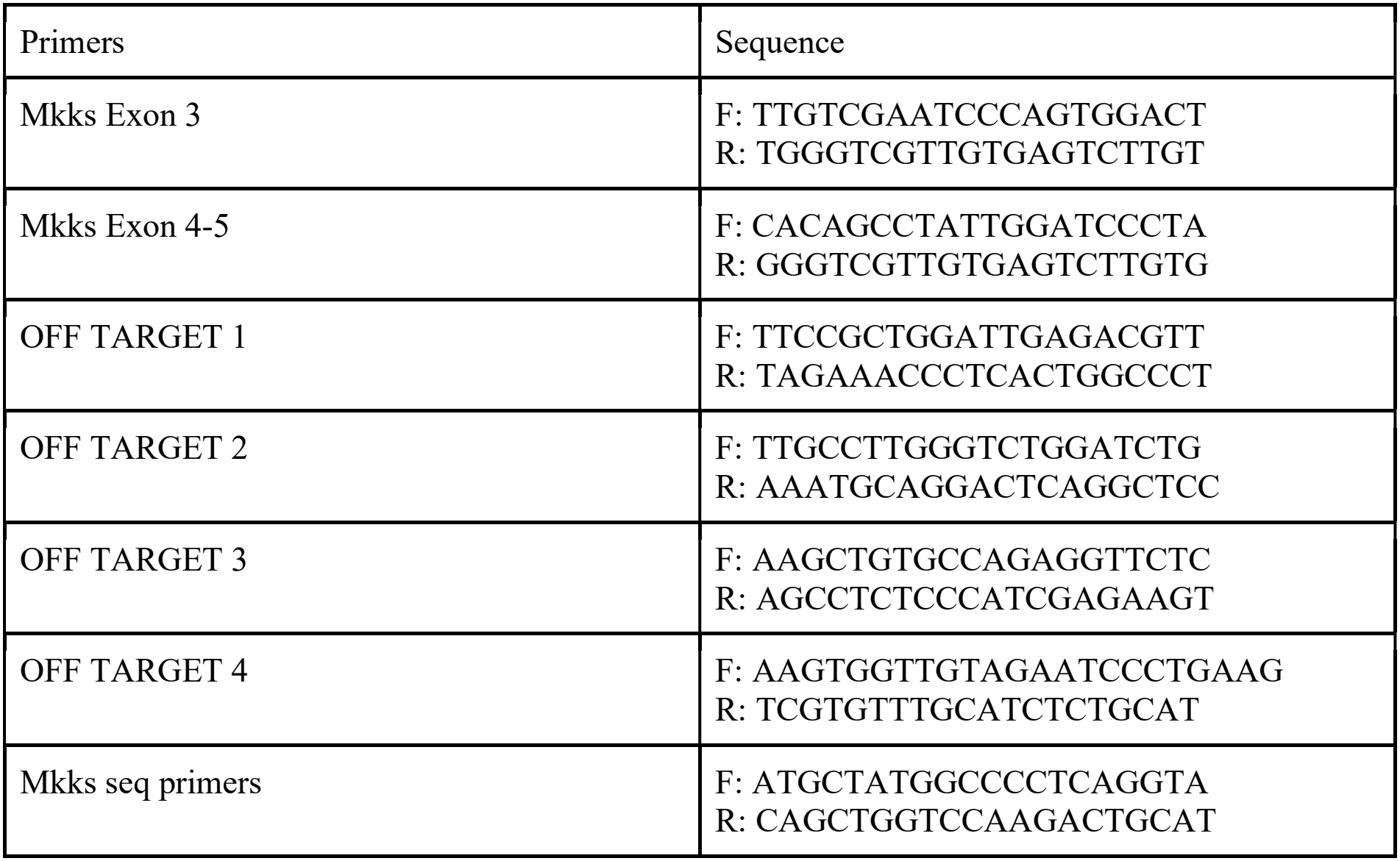
List of primers for CRISPR OFF target screening.

**Table 2:**
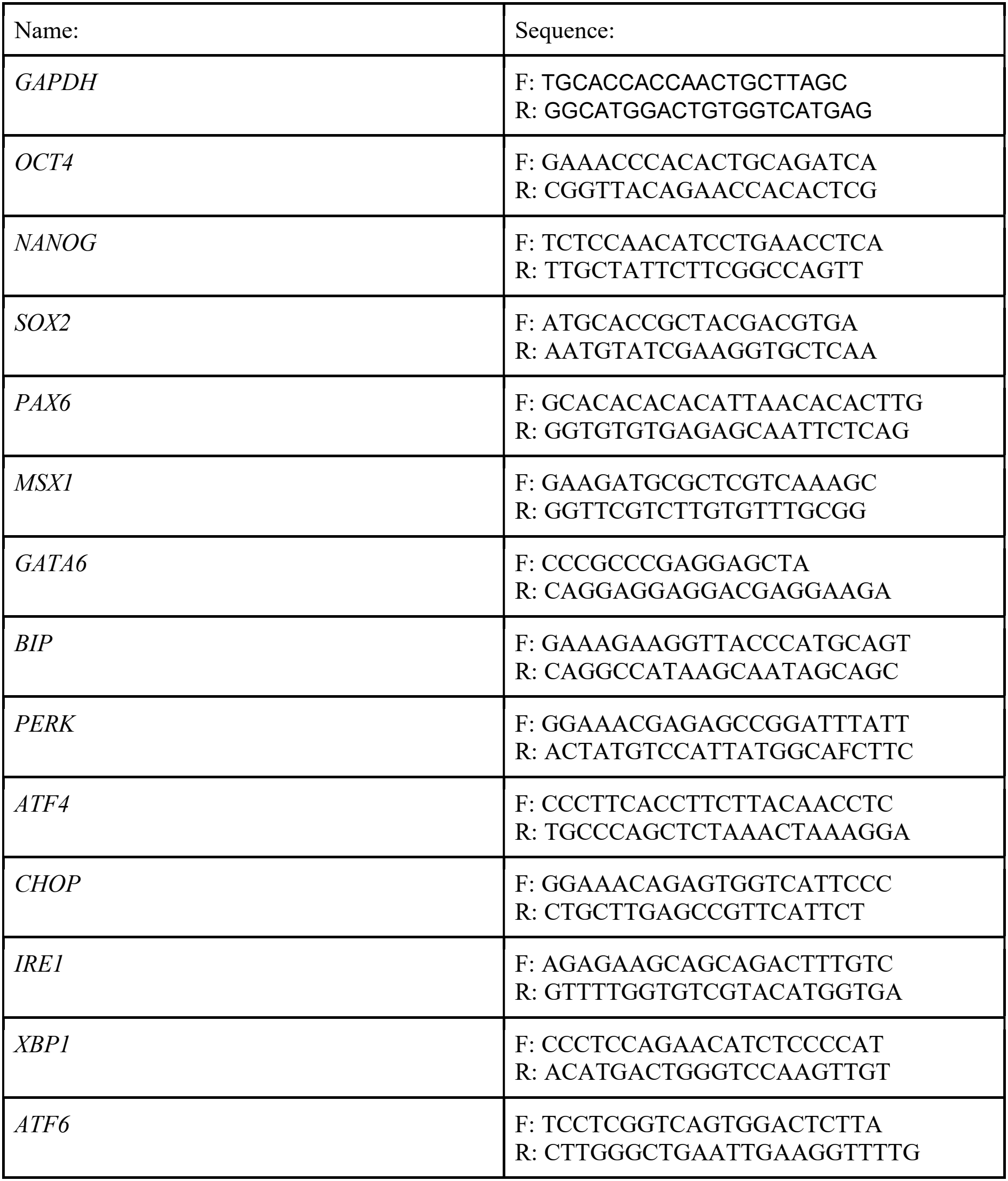
List of primers.

### Next-generation sequencing (NGS)

RNA integrity was checked on the Fragment Analyzer using RNA Kit 15 nt (Agilent Technologies, Santa Clara, CA, USA). 500 ng of total RNA was used as input for library preparation using QuantSeq 3′ mRNA-Seq FWD with UDI 12 nt Kit (v.2) (Lexogen GmbH, Vienna, Austria) in combination with UMI Second Strand Synthesis Module for QuantSeq FWD. Quality control for library quantity and size distribution was done using QuantiFluor dsDNA System (Promega Corporation, Madison, WI, USA) and High Sensitivity NGS Fragment Analysis Kit (Agilent Technologies). Final library pool was sequenced on NextSeq using High Output Kit v2.5 75 cycles (Illumina Inc., San Diego, CA, USA) in single-end mode, resulting in a minimum of 10 million reads per sample. Quality check of raw single-end fastq reads was carried out by FastQC. Reads were assigned to Ensembl release 109 genes with featureCounts (Rsubread v2.20.0 (46); exon level summarised by gene_id, unstranded, multi-mapping and multi-overlapping reads excluded). Genes with a total count of at least 10 across all samples were normalised (median-of-ratios) and tested for differential expression (BBS6 knockout vs isogenic control, Wald test, Benjamini-Hochberg adjustment) with DESeq2 (47) v1.46.0 in R v4.4.2.

### Immunofluorescence assay

Retinal organoids were washed with PBS and fixed in 4% paraformaldehyde (PFA) in PBS for 30 min at room temperature. Following fixation, organoids were washed three times with PBS and cryoprotected overnight at 4°C in 30% sucrose. Organoids were then embedded in Tissue-Tek® O.C.T. Compound (Sakura Finetek Europe B.V., Alphen aan den Rijn, The Netherlands), frozen on dry ice, and stored at −20°C until sectioning. Cryosections (7 μm) were prepared using a Leica CM1850 cryostat (Leica Biosystems, Nussloch, Germany) and allowed to air dry for 20 min at room temperature. Sections were washed three times with PBS and blocked for 1 h at room temperature in blocking buffer consisting of 0.3% Triton X-100 and 5% normal goat serum (NGS) in PBS. Primary antibodies were diluted in antibody diluent (PBS containing 0.3% Triton X-100 and 1% bovine serum albumin) and incubated overnight at 4°C in a humidified chamber. The primary antibodies and their working dilutions are listed in **Table 3**. Following primary antibody incubation, sections were washed three times with antibody diluent and incubated for 1 h at room temperature with the appropriate Alexa Fluor-conjugated secondary antibodies (Goat anti-Mouse IgG Alexa Fluor 488 and Goat anti-Rabbit IgG Alexa Fluor 594; 1:500; Thermo Fisher Scientific). Cell nuclei were counterstained with DAPI for 5 min, followed by five washes with PBS and a final rinse with distilled water. Sections were mounted using Fluoroshield™ mounting medium (Sigma-Aldrich) and coverslipped. Confocal z-stack images were acquired using a Zeiss LSM 880 laser scanning confocal microscope (Carl Zeiss Microscopy GmbH, Jena, Germany) using a 63× water-immersion objective. Image acquisition was performed using ZEN software (Carl Zeiss). Three-dimensional visualization was carried out using Imaris (Oxford Instruments). Image analysis and quantification, including fluorescence intensity measurements, protein colocalization, and morphometric analyses such as outer segment area and length, were performed using Fiji/ImageJ. The specific antibodies and quantitative analyses performed for each experiment are indicated in the corresponding figure legends.

**Table 3:**
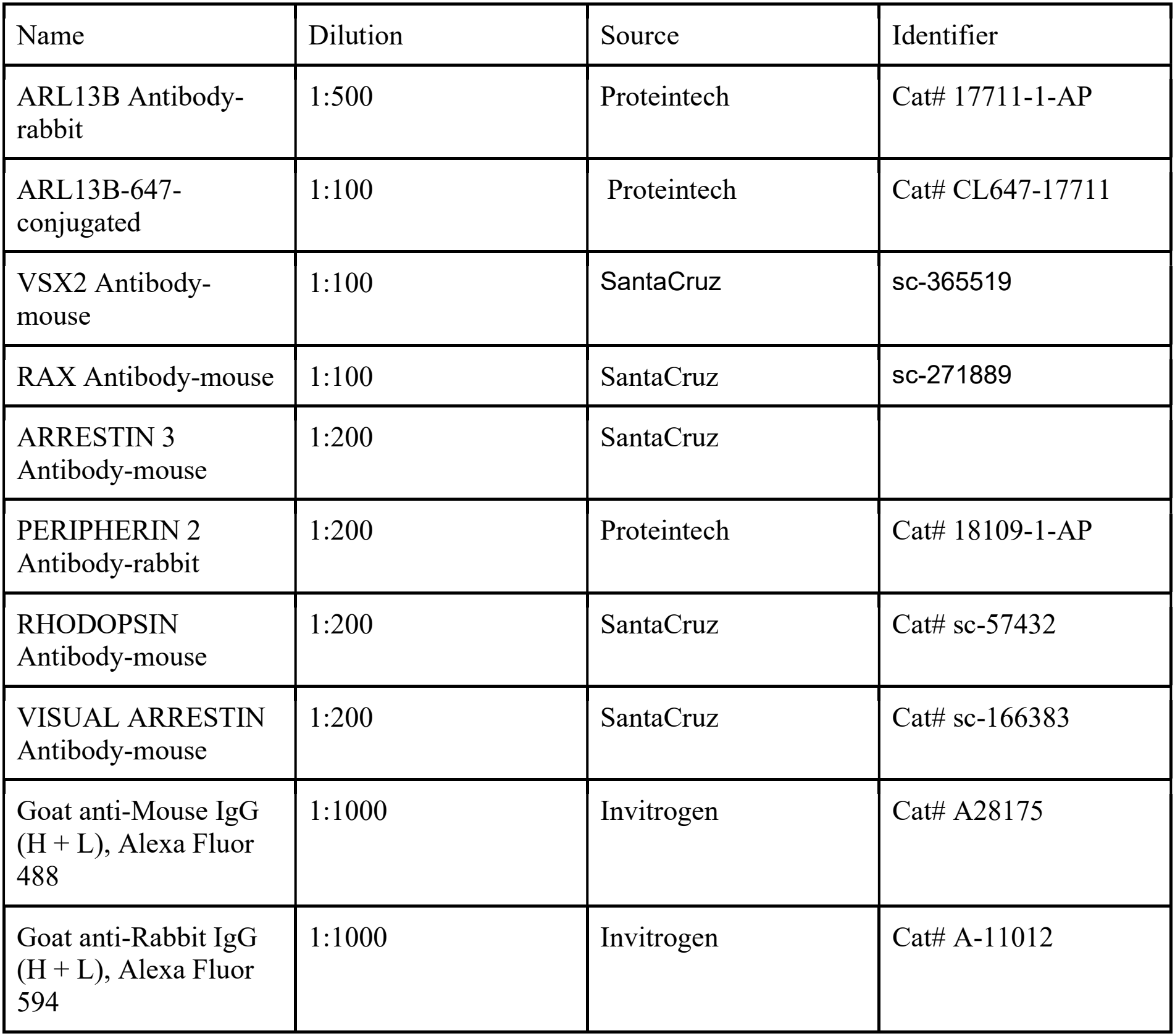
List of antibodies.

## DATA AVAILABILITY

NGS data has been deposited to GEO under the accession number: GSE361133. Any additional requests for information can be directed to and will be fulfilled by the corresponding author.

## ACKNOWLEDGENET

This publication was supported by the Ministry of Health of the Czech Republic grant nr. NU22-07-00380. MB was supported by the Czech Science Foundation (grant GA23-07631S). We acknowledge the CF Genomics and the CF Bioinformatics supported by the NCMG research infrastructure (LM2023067 funded by MEYS CR) for their support with obtaining scientific data presented in this paper. We acknowledge the core facility CELLIM supported by the Czech-BioImaging large RI project (LM2023050 funded by MEYS CR) for their support with obtaining scientific data presented in this paper. We acknowledge CREATIC (funded by the European Union No. 101059788) and MED MUNI (MUNI/A/1835/2025)

## Notes

https://www.ncbi.nlm.nih.gov/geo/query/acc.cgi?acc=GSE361133

### Competing Interest Statement

The authors have declared no competing interest.

