## Supplementary material for "Impaired light-induced proteostasis underlies photoreceptor protein trafficking defects in BBS6-deficient human retinal organoids"

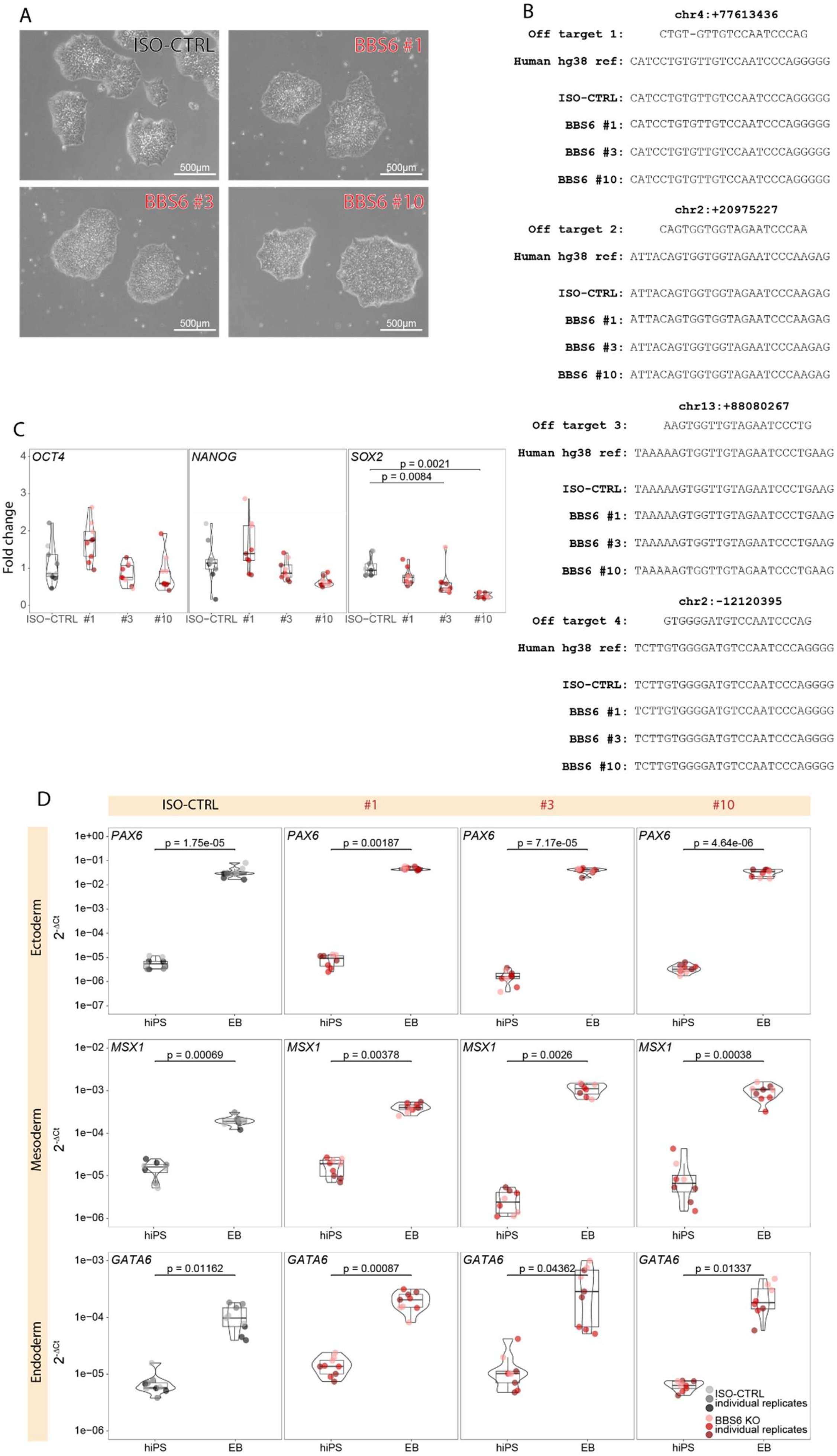

A
ISO-CTRL
500µm
BBS6 #1
500µm
BBS6 #3
500µm
BBS6 #10
500µm
B
chr4:+77613436
Off target 1: CTGT-GTTGTCCAATCCCAG
Human hg38 ref: CATCCTGTGTTGTCCAATCCCAGGGGG
ISO-CTRL: CATCCTGTGTTGTCCAATCCCAGGGGG
BBS6 #1: CATCCTGTGTTGTCCAATCCCAGGGGG
BBS6 #3: CATCCTGTGTTGTCCAATCCCAGGGGG
BBS6 #10: CATCCTGTGTTGTCCAATCCCAGGGGG
chr2:+20975227
Off target 2: CAGTGGTGGTAGAATCCCAA
Human hg38 ref: ATTACAGTGGTGGTAGAATCCCAAGAG
ISO-CTRL: ATTACAGTGGTGGTAGAATCCCAAGAG
BBS6 #1: ATTACAGTGGTGGTAGAATCCCAAGAG
BBS6 #3: ATTACAGTGGTGGTAGAATCCCAAGAG
BBS6 #10: ATTACAGTGGTGGTAGAATCCCAAGAG
chr13:+88080267
Off target 3: AAGTGGTTGTAGAATCCCTG
Human hg38 ref: TAAAAAGTGGTTGTAGAATCCCTGAAG
ISO-CTRL: TAAAAAGTGGTTGTAGAATCCCTGAAG
BBS6 #1: TAAAAAGTGGTTGTAGAATCCCTGAAG
BBS6 #3: TAAAAAGTGGTTGTAGAATCCCTGAAG
BBS6 #10: TAAAAAGTGGTTGTAGAATCCCTGAAG
chr2:-12120395
Off target 4: GTGGGGATGTCCAATCCCAG
Human hg38 ref: TCTTGTGGGGATGTCCAATCCCAGGGG
ISO-CTRL: TCTTGTGGGGATGTCCAATCCCAGGGG
BBS6 #1: TCTTGTGGGGATGTCCAATCCCAGGGG
BBS6 #3: TCTTGTGGGGATGTCCAATCCCAGGGG
BBS6 #10: TCTTGTGGGGATGTCCAATCCCAGGGG
C
Fold change
4 3 2 1 0
*OCT4*
ISO−CTRL #1 #3 #10
*NANOG*
ISO−CTRL #1 #3 #10
*SOX2*
p = 0.0021
p = 0.0084
ISO−CTRL #1 #3 #10
D
ISO-CTRL #1 #3 #10
Ectoderm
$2^{-\Delta Ct}$
1e+00 1e−01 1e−02 1e−03 1e−04 1e−05 1e−06 1e−07
*PAX6* p = 1.75e-05 hiPS EB
*PAX6* p = 0.00187 hiPS EB
*PAX6* p = 7.17e-05 hiPS EB
*PAX6* p = 4.64e-06 hiPS EB
Mesoderm
$2^{-\Delta Ct}$
1e−02 1e−03 1e−04 1e−05 1e−06
*MSX1* p = 0.00069 hiPS EB
*MSX1* p = 0.00378 hiPS EB
*MSX1* p = 0.0026 hiPS EB
*MSX1* p = 0.00038 hiPS EB
Endoderm
$2^{-\Delta Ct}$
1e−03 1e−04 1e−05 1e−06
*GATA6* p = 0.01162 hiPS EB
*GATA6* p = 0.00087 hiPS EB
*GATA6* p = 0.04362 hiPS EB
*GATA6* p = 0.01337 hiPS EB
ISO-CTRL individual replicates
BBS6 KO individual replicates

***Figure S1. Characterization of BBS6 knockout hiPSC lines. (A)*** *Representative bright-field images of all generated BBS6 knockout (KO) hiPSC clones (#1, #3, and #10) and the parental ISO-CTRL line. Scale bars: 500 μm.* ***(B)*** *Analysis of predicted CRISPR/Cas9 off-target sites. The four highest-ranking candidate off-target loci identified using the IDT CRISPR off-target prediction tool were amplified and sequenced in ISO-CTRL and all BBS6 KO clones. Sequence alignment revealed no insertions, deletions, or nucleotide substitutions at any examined off-target site, confirming the specificity of CRISPR/Cas9-mediated genome editing.* ***(C)*** *Assessment of pluripotency marker expression in ISO-CTRL and BBS6 KO hiPSC lines by quantitative PCR (qPCR). Expression levels of the pluripotency-associated genes OCT4 (POU5F1), SOX2, and NANOG were comparable between ISO-CTRL and BBS6 KO clones. Data are presented as relative expression levels ($2^{-}\Delta Ct$). Statistical analysis was performed on $\Delta Ct$ values using an unpaired Welch’s t-test.* ***(D)*** *Evaluation of spontaneous trilineage differentiation capacity usingembryoid body (EB) formation. Expression of lineage-specific markers was assessed by qPCR in undifferentiated hiPSCs and corresponding embryoid bodies (EBs) derived from ISO-CTRL and BBS6 KO clones. Differentiation toward the ectoderm, mesoderm, and endoderm lineages was evaluated using PAX6, MSX1, and GATA6, respectively. Data are presented as relative expression levels ($2^{-}\Delta Ct$). Statistical analysis was performed on $\Delta Ct$ values using an unpaired Welch’s t-test.*

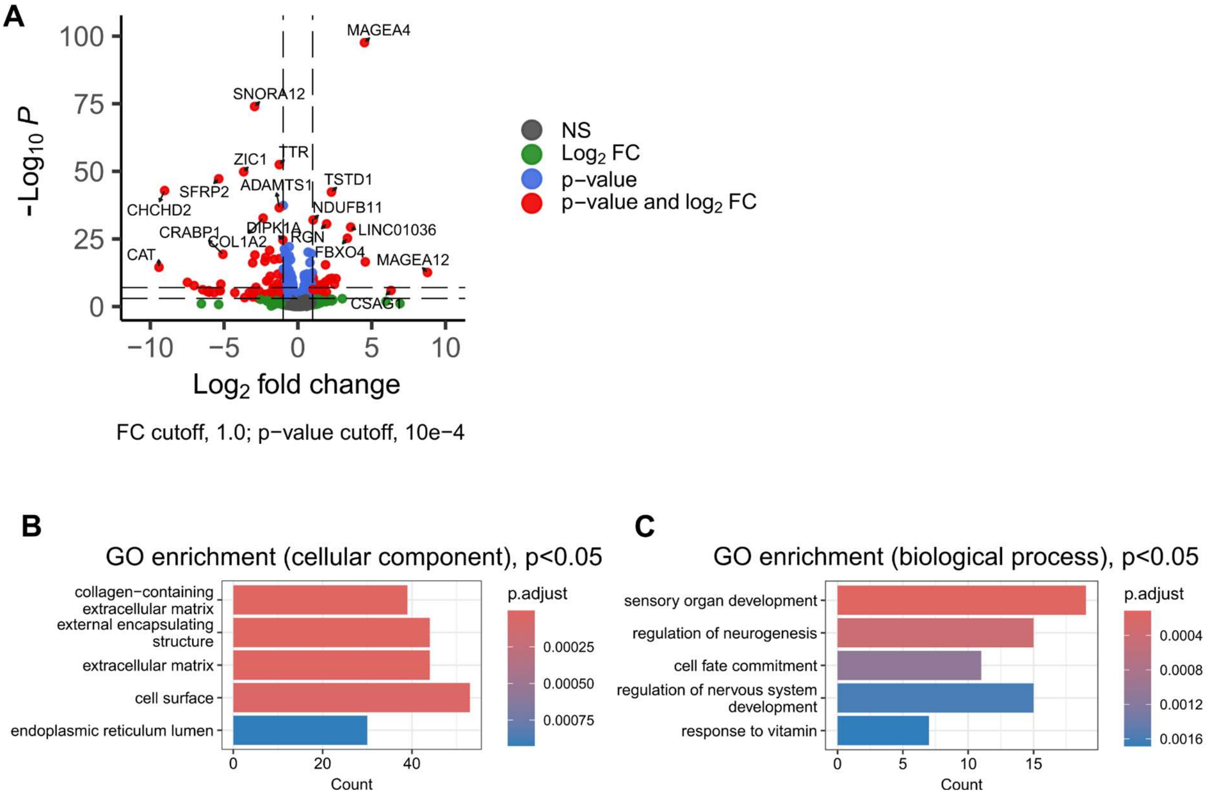



***Figure S2. Transcriptomic alterations in BBS6 knockout hiPSC-derived RPE cells. (A)*** *Volcano plot showing differential gene expression between ISO-CTRL and BBS6 KO (clone #1) iRPE cells as determined by RNA sequencing. Each point represents a single gene. Genes were classified according to statistical significance and expression change thresholds: non-significant (NS, grey), significant fold change only (green), significant p-value only (blue), and genes meeting both significance criteria (red).* ***(B)*** *Gene Ontology (GO) enrichment analysis of significantly differentially expressed genes in the cellular component category. The top enriched biological processes are shown ranked according to gene ratio. Bar color indicates adjusted p-value (padj).* ***(C)*** *Gene Ontology (GO) enrichment analysis of significantly differentially expressed genes in the biological process category.*

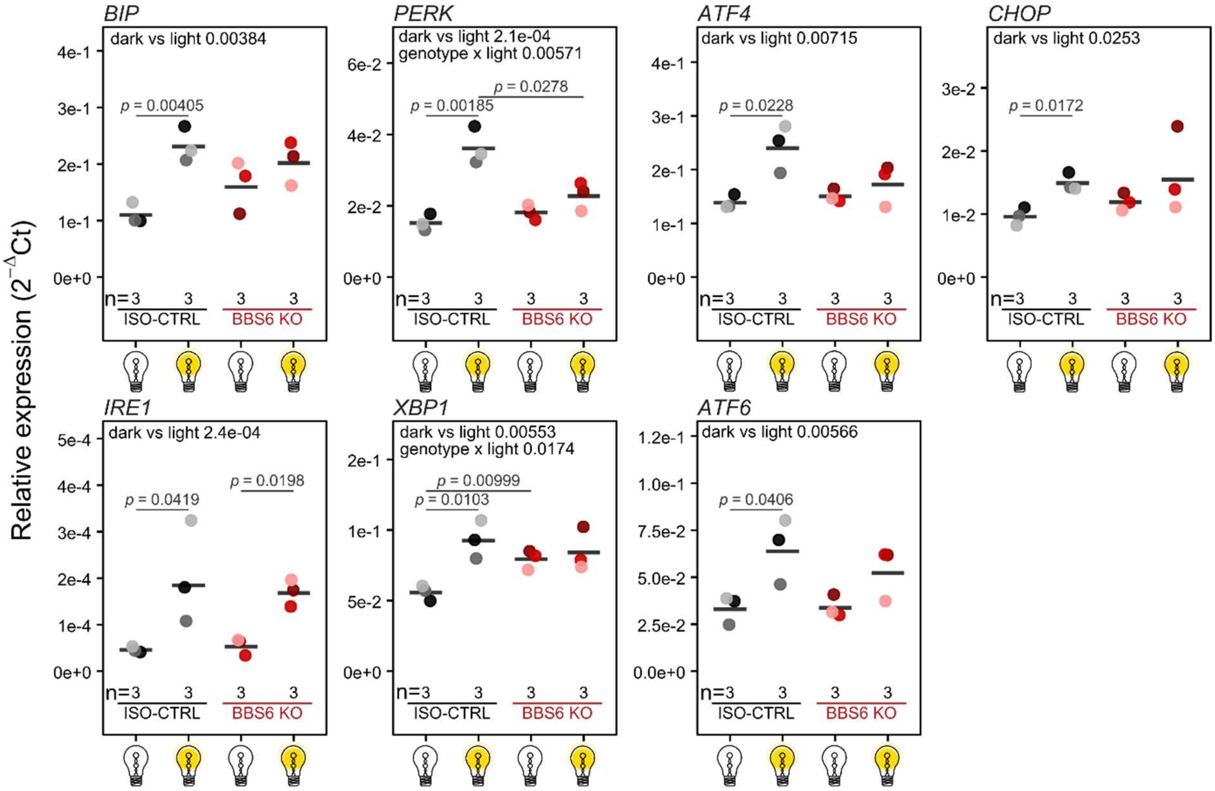


***Figure S3. Relative expression (2^-ΔCt against GAPDH) of seven UPR transcripts in retinal organoids.*** *Each panel shows all four groups: isogenic control (ISO-CTRL, black) and BBS6 knockout (BBS6 KO, red), each in the dark and in the light. Technical triplicates of each run were averaged on the ΔCt scale. Dots are the three independent differentiations (runs 1-3, light to dark shading); the horizontal bar is the group mean. Numbers below the x axis give n. Statistics were computed on the log2 scale (-ΔCt). Each gene was analysed by two-way ANOVA with genotype and light as fixed factors (n = 3 differentiations per cell, 8 residual degrees of freedom); ANOVA terms are printed above each panel and only where* $p < 0.05$*. No technical replicates were excluded.*

### (a) Group values and light response

| Marker | Genotype | TUDCA | n | Dark | Light | Light responsiveness [95% CI] | p |
|---|---|---|---|---|---|---|---|
| ARR3 (cones) | ISO-CTRL | − | 5 / 5 | 1.29 [1.19–1.40] | 1.60 [1.39–1.85] | 1.24 [1.08–1.43] | 0.009 |
| | | + | 5 / 5 | 1.11 [0.99–1.23] | 1.41 [1.36–1.46] | 1.27 [1.14–1.42] | 0.004 |
| | BBS6 KO | − | 5 / 4 | 1.51 [1.33–1.72] | 1.32 [1.13–1.54] | 0.87 [0.75–1.03] | 0.086 |
| | | + | 4 / 4 | 1.30 [1.22–1.39] | 1.47 [1.38–1.57] | 1.13 [1.05–1.21] | 0.011 |
| SAG (rods) | ISO-CTRL | − | 3 / 4 | 1.13 [1.01–1.26] | 1.27 [1.20–1.34] | 1.12 [1.03–1.23] | 0.045 |
| | | + | 6 / 6 | 1.08 [1.01–1.16] | 1.16 [1.09–1.24] | 1.08 [0.99–1.17] | 0.072 |
| | BBS6 KO | − | 4 / 3 | 1.09 [0.97–1.22] | 1.10 [0.98–1.23] | 1.01 [0.90–1.13] | 0.862 |
| | | + | 4 / 3 | 1.14 [1.06–1.21] | 1.28 [1.19–1.37] | 1.12 [1.05–1.20] | 0.013 |

*Values are geometric mean OS/proximal intensity ratios [95% CI] per organoid; n, number of organoids (dark / light). Light responsiveness is the ratio of the light to the dark geometric mean, with 1.0 denoting no response and values below 1.0 an inverted response. p, Holm-adjusted Welch t test for the effect of light within each TUDCA level (two comparisons per genotype).*

### (b) Model terms

| Effect | ARR3 (cones) | SAG (rods) |
| --- | --- | --- |
| Genotype | $F(1,29) = 2.37$, $p = 0.135$ | $F(1,25) = 0.18$, $p = 0.678$ |
| Light | $F(1,29) = 17.97$, $p = 2.1 \times 10^{-4}$ | $F(1,25) = 16.13$, $p = 4.8 \times 10^{-4}$ |
| TUDCA | $F(1,29) = 9.45$, $p = 0.005$ | $F(1,25) = 0.71$, $p = 0.407$ |
| Genotype × Light | $F(1,29) = 19.92$, $p = 1.1 \times 10^{-4}$ | $F(1,25) = 0.69$, $p = 0.414$ |
| Genotype × TUDCA | $F(1,29) = 5.10$, $p = 0.032$ | $F(1,25) = 16.56$, $p = 4.1 \times 10^{-4}$ |
| Light × TUDCA | $F(1,29) = 7.04$, $p = 0.013$ | $F(1,25) = 0.74$, $p = 0.397$ |
| Genotype × Light × TUDCA | $F(1,29) = 4.84$, $p = 0.036$ | $F(1,25) = 3.66$, $p = 0.067$ |
| Light × TUDCA within ISO-CTRL | $F(1,16) = 0.11$, $p = 0.744$ | $F(1,15) = 0.58$, $p = 0.459$ |
| Light × TUDCA within BBS6 KO | $F(1,13) = 11.18$, $p = 0.0053$ | $F(1,10) = 3.96$, $p = 0.075$ |

*Type III sums of squares from least-squares models on log2(OS/proximal ratio) with sum-to-zero coding. The last two rows give the pre-specified primary test, fitted separately within each genotype. Full statistical reporting, including assumption checks, HC3-robust p values and all pairwise comparisons, is provided in Table S6.*

***Table S1. Light- and TUDCA-dependent arrestin compartmentalisation in ISO-CTRL and BBS6 KO retinal organoids.*** *All analyses were performed at the organoid level on log2-transformed OS/proximal intensity ratios. ISO-CTRL, isogenic control; TUDCA, tauroursodeoxycholic acid (2 mM, 24 h); OS, outer segment.*
